# Fermented foods modulate gut microbiota composition and metabolism in the fecal fermentation MicroColon model: potential implications for gastrointestinal health and the gut-brain axis

**DOI:** 10.64898/2026.12.17.774856

**Authors:** Guus A.M. Kortman, Eric R Hester, Nicolas Vecchini-Santaella, Avis D.W. Nugroho, Heekyoung Jung, Claire Price, Sofia Dashko, Bruno Pot, Olaf F.A. Larsen, Rober Kemperman, Nabil Bosco, Jolanda M. Lambert, Koen Venema, Gabriele Gross

## Abstract

**Introduction:** Fermented foods are increasingly associated with health benefits, potentially through modulation of the gut microbiota and gut-microbiota-brain axis. Given their diversity, biologically relevant high-throughput methods are needed to screen their effects on the gut microbiome.

**Methods:** In this study, an adapted INFOGEST upper gastrointestinal digestion protocol was combined with an *ex vivo* colonic fermentation model (MicroColon), using fecal microbiota from 10 healthy adult donors. Microbial responses were assessed by shotgun metagenomics and targeted metabolomics, including short-chain fatty acids (SCFAs), tryptophan metabolites, biogenic amines, indoles, and neurotransmitters.

**Conclusions:** Fermented foods modulated microbial composition and metabolism in a product-specific and donor-dependent manner. Production of SCFAs, γ-aminobutyric acid (GABA), and tryptophan-derived metabolites increased. Product-associated taxa were detected after fermentation, while butyrate-producing species were enriched. Collectively, these findings demonstrate that the integrated digestion-MicroColon platform provides a biologically relevant approach for screening fermented foods, generating mechanistic hypotheses, and informing future human intervention studies.

**Graphical Abstract:** 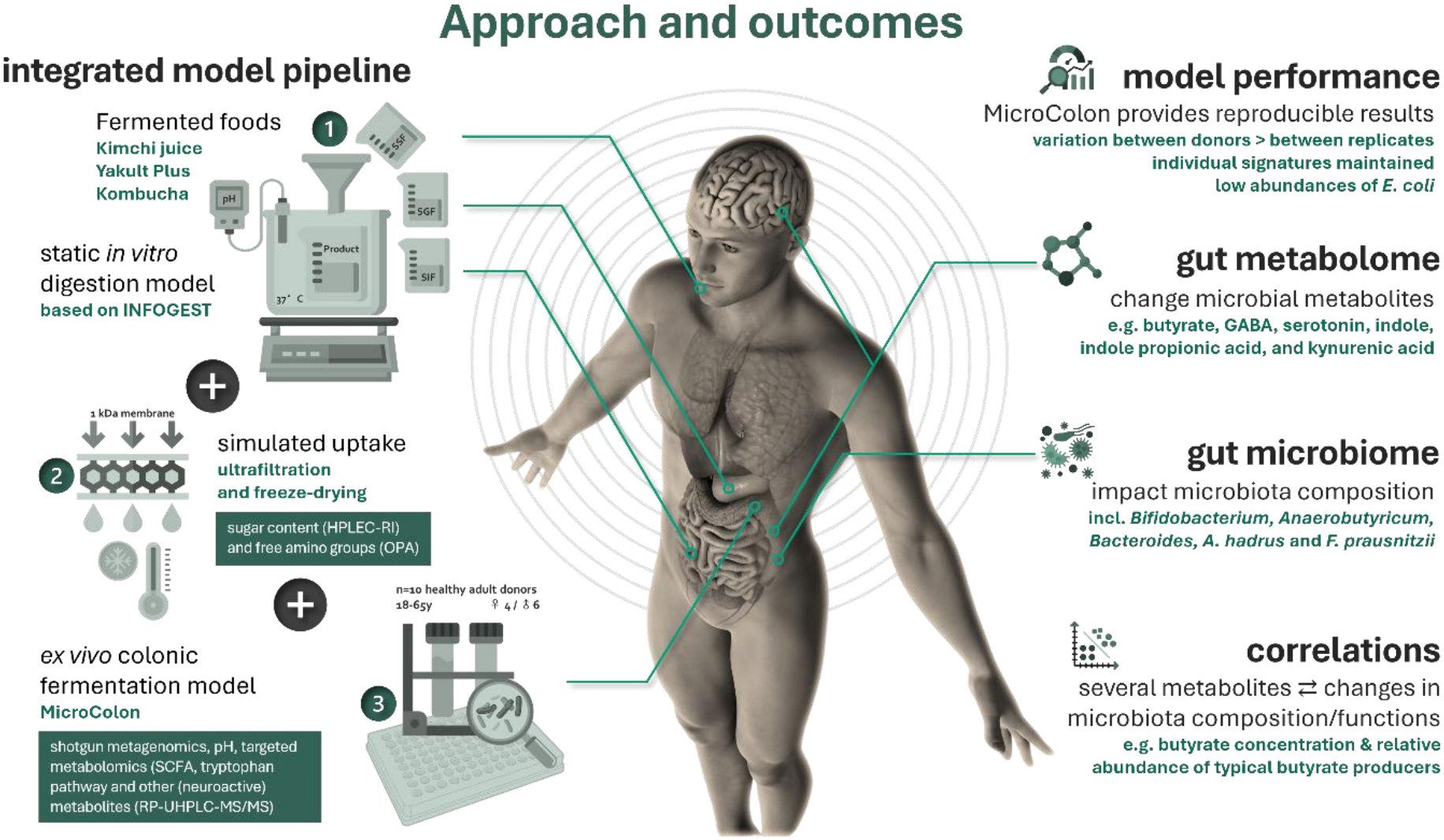

## 1. Introduction

Fermented foods have a long history of consumption and are increasingly associated with beneficial health effects. Traditionally, their positive impact has been attributed to improved food preservation, enhanced nutritional value, and the presence of bioactive compounds generated during fermentation (Leeuwendaal et al., 2022; Marco et al., 2017; Mukherjee et al., 2024; Tamang et al., 2020). More recently, attention has shifted to their potential role in modulating the gut microbiota, with emerging evidence linking fermented food consumption to host physiological outcomes beyond the gut, including effects on the gut–brain axis. For instance, certain fermented dairy, cereal, and vegetable products have been reported to influence microbial composition, short-chain fatty acid (SCFA) production, and neurotransmitter-related metabolites, suggesting possible pathways by which fermented foods could affect mood, cognition, and overall mental health (Balasubramanian et al., 2024; Bonnechère et al., 2022; Peirce & Alviña, 2019; Sarkar et al., 2018; Selhub et al., 2014; Taylor & Holscher, 2018). SCFAs such as acetate, propionate, and butyrate can cross the blood–brain barrier and modulate neuroinflammation, microglial activation, and appetite regulation (Dalile et al., 2019; Silva et al., 2020). In addition, several microbial metabolites act as neurotransmitters or precursors thereof: gut bacteria can synthesize e.g. γ-aminobutyric acid (GABA), serotonin (5-hydroxytryptamine, 5-HT), and dopamine from dietary substrates (O’Mahony et al., 2015; Strandwitz, 2018; Vuong et al., 2017). Tryptophan-derived indole metabolites, including indole-3-acetate (ILA) and indole-3-propionate (IPA), also influence host serotonin signaling, thereby linking microbial activity to mood regulation (Agus et al., 2018; Gao et al., 2018). Other metabolites implicated in gut–brain communication include histamine, produced by e.g. certain lactic acid bacteria, *Allisonella histaminiformans* and certain *Enterobacteriaceae* spp., and secondary bile acids, which can act on host receptors involved in stress response and cognition (DeBeer & Bell, 2024; Garner et al., 2002; Ridlon et al., 2016). Together, these findings underscore the potential of fermented foods to influence the gut–brain axis by modulating microbial metabolic outputs.

Beyond neuromodulation, microbially derived metabolites have also been recognized as key regulators of intestinal barrier integrity and mucosal immunity, providing additional mechanistic routes by which fermented foods may influence systemic physiology and the gut–brain axis. SCFAs—particularly butyrate—support barrier function by fueling colonocytes and promoting tight junction assembly and transepithelial resistance (Peng et al., 2009). SCFAs also shape immune function through G protein-coupled receptor (GPCR) signaling and epigenetic modulation with histone deacetylase (HDAC) inhibition, broadly shifting responses toward anti-inflammatory phenotypes and regulatory pathways (Gong et al., 2021). In parallel, tryptophan-derived indoles such as indole-3-acetic acid (IAA), indole-3-propionic acid (IPA), and indole-3-lactic acid (ILA) can enhance epithelial homeostasis by activating host receptors including the aryl hydrocarbon receptor (AhR) and, for IPA, the pregnane X receptor (PXR), thereby supporting barrier maintenance and mucosal immune programs (Flannigan et al., 2023; Venu et al., 2019; Yang et al., 2025; Yu et al., 2023). Notably, ILA has been reported to regulate intestinal homeostasis through epithelium–immune cell crosstalk, consistent with a role in linking microbial metabolism to barrier protection and immune regulation (Yu et al., 2023). Finally, the polyamine spermidine has been shown to protect gut barrier integrity (via upregulation of tight junction and mucus-associated markers) in mice, while also modulating immune cell differentiation and anti-inflammatory macrophage programs (Carriche et al., 2021; Liu et al., 2020; Ma et al., 2020). Collectively, these metabolite-driven effects on barrier function and immunity may reinforce the capacity of fermented foods to influence host physiology and neuroimmune signaling through microbiota-dependent pathways.

Despite the growing interest in fermented foods, their reported effects on host health and gut-microbiota-brain communication, the current evidence base remains limited and heterogeneous. Fermented foods are highly diverse, ranging from dairy and soy-based products to vegetables and beverages, and vary in microbial cultures and processing conditions. Therefore results across studies have been inconsistent and hard to compare (Bell et al., 2018; Marco et al., 2017, 2021; Stiemsma et al., 2020). Moreover, clinical investigations often differ in populations and methodology, which complicates direct comparisons and hinders the identification of unifying mechanisms. In addition, considering the inherent low effect size of nutritional interventions, intraindividual fluctuations of the biomarkers monitored may negatively impact on the statistical power (Larsen et al., 2020). As a result, systematic insights into how fermented foods modulate the gut microbiota and contribute to host physiology, particularly in the context of the gut–brain axis, remain sparse.

To address these knowledge gaps, biologically relevant, high-throughput approaches are needed to standardize screening of fermented foods and their potential impact on the gut microbiome. Such platforms are essential not only for assessing microbiota compositional changes, but also for linking these changes to functional metabolic outputs, thereby providing mechanistic insights into host–microbe interactions (Payne et al., 2012; Valentino et al., 2024; Van den Abbeele et al., 2010; Venema & van den Abbeele, 2013).

In this study, we combined an upper gastrointestinal digestion simulation (adapted INFOGEST protocol) with an *ex vivo* colonic fermentation model (MicroColon). The INFOGEST protocol provides a physiologically relevant predigestion step, generating substrates that closely mimic those entering the colon (Brodkorb et al., 2019; Minekus et al., 2014; Mulet-Cabero et al., 2020), while reduction of small digestion products via ultrafiltration ensures that downstream microbial responses are attributable to the fermented food matrix rather than low-molecular weight compounds that would be absorbed under physiological conditions. Subsequent fermentation in the MicroColon model allows investigation of both microbiota compositional dynamics and metabolic responses, including SCFA and metabolites associated with the gut–brain axis.

Batch fermentation models such as MicroColon offer distinct advantages for screening purposes: they are simple to operate, enable parallel high-throughput testing, generate results within relatively short timeframes, and can provide results translatable to the *in vivo* situation (Venema & van den Abbeele, 2013; Verhoeckx et al., 2015; Williams et al., 2015; Hoevenaars et al., 2025). While they cannot capture all aspects of the complex gut ecosystem; their scalability and reproducibility make them highly valuable tools for early-stage evaluation of dietary substrates, including fermented foods, and for generating hypotheses on mechanisms of action.

Here, we applied this integrated approach to systematically evaluate the effects of different fermented foods, kimchi juice, kombucha and Yakult Plus, on gut microbiota composition and metabolic activity, with a specific focus on metabolites implicated in gut health, immunity and gut–brain communication.

## 2. Materials & Methods

### 2.1 Fermented food products

Kimchi juice was prepared from sliced Bibigo kimchi (pool of 3 packs of 150g, purchased locally) that was gently homogenized in a stomacher (30s, low speed blending) and subsequently filtered through Whatman paper (520 BII 1/2 d). Kombucha was prepared by infusing a 50 g/L sucrose solution with 12g/l of organic green tea for 3 minutes at around 90°C. The resulting infusion was cooled down to ca 20°C at which point the microbial starter, consisting of yeast and bacteria, was added. The product was left to ferment at 20°C for 6-8 days. At the end of fermentation, the resulting kombucha was filtered in line to remove microbes from the final product. Yakult Plus was purchased at a local supermarket.

### 2.2 Pre-digestion of fermented food products

#### 2.2.1 In vitro simulated upper gastrointestinal digestion

A semi-dynamic *in vitro* model based on INFOGEST (Brodkorb et al., 2019; Mulet-Cabero et al., 2020), with modifications, was applied to simulate oro-gastro-small intestinal passage. 20g of the fermented foods were used as input for the digestion. A 5% (w/w) solution of whey protein isolate (WPI, Nutri Whey Isolate Regular, Friesland Campina DMV B.V., Amersfoort, The Netherlands) in 20 ml MQ water was used as a control. As negative control, a blank digest of 20 ml MilliQ water (MQ) was subjected to the same digestion protocol.

Before the actual digestion, for each sample it was determined which volumes of acid (10M HCl) and base (5M NaOH) were required to adjust the Simulated Gastric Fluid (SGF) and Simulated Intestinal Fluid (SIF) to pH 3.0 and pH 7.0, respectively. pH 3.0 was applied during the static gastric phase, as described in the static INFOGEST 2.0 protocol.

During the simulated digestion (at 37 °C in a water bath under constant mixing), kimchi juice, kombucha, Yakult Plus, WPI and blank (MQ) were first subjected to oral simulated digestion. 800 µl of eSSF (electrolyte Simulated Salivary Fluid), 5 µl 0.3M CaCl_2_(H_2_O)_2_, 50 µl containing 150 U amylase (A1031, Sigma-Aldrich, Merck KGaA, Darmstadt, Germany) and 145 µl MQ was added to the 20 g of product. After 2 min, 0.2 ml of Basal (10% of the total gastric secretion; considered to be already present in the stomach) was added, and 1.8 ml eSGF (electrolyte Simulated Gastric Fluid) with HCl (to reach pH 3.0) and 8,000 U pepsin (P7000, from porcine gastric mucosa, Sigma-Aldrich, Merck KGaA) was gradually added using a peristaltic pump (RS232, Watson-Marlow, Milton Keynes, UK) for the next 30 min. Next, 2.5 ml eSIF (electrolyte Simulated Intestinal Fluid) + 200 µl of 800 U (TAME U trypsin/ml) pancreatin (P7545, Sigma-Aldrich, Merck KGaA) + 0.5 ml bile salts (160 mmol/l) (B3883 Sigma-Aldrich Merck KGaA) + 0.8 ml NaOH (5M) in MQ (to reach pH 7) was added over the next 7 min using the same peristaltic pump. This mixture representing the intestinal stage was incubated for 120 min. All digestions were performed in duplicate. After the intestinal stage (I120), samples were taken for ortho-phthalaldehyde (OPA)-analysis and sugar analysis, next the digests were subjected to ultrafiltration to simulate small intestinal absorption.

#### 2.2.2 Simulation of small intestinal absorption by ultrafiltration

Digests were applied to 1 kDa ultrafiltration tubes (Cytiva Macrosep Advance, Fisher Scientific) and centrifuged at 5,000 g and at 4 °C for ∼2 h (depending on filtration speed) with in between diafiltration using SSF-SGF-SIF (mixture in same ratio as in the intestinal stage). Samples were collected for sugar analysis and retentates were freeze dried to concentrate and conserve them until further use in the MicroColon experiment. Briefly, ultrafiltered samples were frozen at -20 °C for a minimum of 2 h to ensure complete solidification. Subsequently, samples were transferred to a freeze-dryer (Edwards Modulyo, Burgess Hill, UK) and subjected to lyophilization under vacuum of 0.1 mbar at a chamber temperature of -30 °C for 96 h.

### 2.3 Protein hydrolysis assessment

Protein hydrolysis was assessed in digests by quantifying the free amino groups using the ortho-phthalaldehyde (OPA) spectrophotometric assay. Briefly, the OPA reagent (12 mM sodium tetraborate, 26 mM DTT, 0.24% sodium dodecyl sulphate (SDS), 6mM OPA) was prepared by first dissolving sodium tetraborate in MQ water. Next, dithiothreitol (DTT) and SDS were added. Finally, this was mixed with OPA, pre-solubilized in methanol. Digest samples (t0 and I120) were centrifuged (20,000 g for 5 min) to obtain supernatants, which were diluted 10-200 times in dilution buffer (OPA reagent without OPA). A 25 µl sample was then incubated at room temperature with 250 µl OPA reagent in a UV-Star-microplate, for 10 min, while shaking. Absorbance was measured at 340 nm. The concentration of free amino groups was calculated based on a calibration curve with 8 leucine standards measured in the same microplate.

### 2.4 Sugar analysis

Neutral mono- and di-saccharides were determined by high-performance ligand exchange chromatography with refractive index detection. Proteins and fat in the pre-digested samples and ultrafiltered samples were precipitated by Grimbely Biggs reagent and removed after centrifugation. 25 µL supernatant was injected on a mixed bed guard in series with two Aminex HPX-87P, 300 x 7.8 mm analytical columns (Bio-Rad, Hercules, USA). The neutral mono and di-saccharides were eluted isocratic with Milli-Q water with a flow rate of 0.400 mL/min. The column oven was held at a temperature of 80°C. Data analysis was performed with Chromeleon software version 7.3.1 (ThermoFisher Scientific, Waltham, USA). Quantitative analyses were performed by using neutral mono and di-saccharides standards (Merck KGaA).

### 2.5 MicroColon *ex vivo* fecal fermentation

#### 2.5.1 Recruitment and fecal sample preparation

Fecal samples were collected from 10 generally healthy, non-smoking, adult volunteers (living in The Netherlands) with the following characteristics: age 24-62 years, 4 females (not pregnant) and 6 males, BMI 19.1-26.1, dietary habits of 7 volunteers were omnivore diets and 3 vegetarians. None of the volunteers ingested antibiotics for at least six months prior to feces collection, nor did they consume laxatives or commercially provided pro- and prebiotic supplements for at least two weeks prior to feces collection (yoghurt and cheese consumption were permitted). Each volunteer was assigned a number (50-59) to be identified in the results section. Written informed consent was obtained from all participants.

All volunteers collected a single fecal sample using a stool collection kit containing a Fecesvanger (Zeijen, The Netherlands), sterile sampling spoon, BD GasPak EZ Pouch System bag (New Jersey, USA), BD GasPak EZ Pouch System with indicator and a 50 mL Cellstar Cellreactor tube (Greiner bio-one, Frickenhaus, Germany). A subsample of fresh feces was transferred to the 50 mL Cellstar Cell reactor tube after which it was carefully sealed in the BD GasPak EZ Pouch System bag together with a BD GasPak EZ Pouch System with indicator. Fecal samples were kept anaerobic and refrigerated, and were transferred to NIZO food research B.V. (The Netherlands) within 16h to an anaerobic chamber (5% CO_2_, 5% H_2_, 90% N_2_) to prepare the fecal inoculates. These were prepared by diluting the stool to 10% (w/v) using 1M anaerobic phosphate buffered saline (PBS) and vortexing to homogenize the feces. The resulting fecal slurries from individual volunteers were used immediately as inoculum for the MicroColon experiment.

#### 2.5.2 Chemicals and test compounds for the MicroColon fermentation experiment

Chemicals were purchased from Merck Life Science Germany GmbH (Darmstadt, Germany), unless stated otherwise. Short-chain fructo-oligosaccharides (scFOS) (Orafti P95) were purchased from Beneo (Mannheim, Germany). 10x concentrated stock solutions of scFOS, dextran from *Leuconostoc* spp. MWCO ∼70,000, and the sugar control (matching average residual mono/disaccharides in the ultrafiltered digests) were prepared by dissolving in MilliQ water and subsequent filter sterilization. From the digested-ultrafiltered-freeze-dried fermented foods and blank digest, 10x concentrated stock solutions were prepared (not filter sterilized) and final test concentrations (mg/ml freeze-dried powder) of the individual digested fermented foods were selected to limit rapidly fermentable mono/disaccharides content to max. 1 mg/ml. This led to final mono/disaccharides concentrations of 0.9-1 mg/ml in the highest dose conditions, minimizing effects attributable solely to residual simple sugar content. Following this approach, the amounts of freeze-dried digested test material added to MicroColon ranged from 1.4 to 13 mg/ml. The blank digest concentration was equivalent to the calculated average amount of digest matrix in the digests of the fermented foods. The non-treated control was gut-like medium without addition of ingredients (water control). Final test concentrations used, arbitrarily assigned as “low” & “high” were: scFOS; 5 & 10 mg/ml, Dextran; 5 & 10 mg/ml, Blank digest; 0.5 & 0.9 mg/ml, Kimchi juice; 6.5 & 13 mg/ml, Yakult Plus; 3.5 & 7 mg/ml, Kombucha; 1.4 & 2.7 mg/ml, Sugar control (galactose: glucose: fructose ratio = 2:1:1); 0.5 and 1 mg/ml.

#### 2.5.3 MicroColon ex vivo fermentation experiment

The NIZO MicroColon model is an anaerobic batch fermentation model based on a 96-well plate format. Using human fecal samples as inoculum and gut-like culture media, the model reproducibly simulates the microbial fermentation processes in the human colon (Orrego et al., 2026). This high-throughput screening model is used to evaluate how ingredients affect gut microbiota composition and metabolism.

A low-carbohydrate gut-like medium (LCM), based on the medium of Macfarlane et al. and Kim et al. was used (Kim et al., 2011; Macfarlane et al., 1998). Homogenized fecal slurries 10% (w/v) were inoculated into the culture medium to a final concentration of 0.1% w/v. Next, 900 µL of inoculated culture medium was added to the wells of 96-deep-well plates containing 100 µL of the 10x concentrated test ingredients, or water control. The plates were sealed using a sterile Silverseal (Greiner Bio-One) and were statically incubated in the anaerobic chamber at 37 °C for 6 and 20 hours. At harvest, pH was measured for each well using a micro (7 mm diameter) pH electrode (Hach, Tiel, The Netherlands). Next, the cell suspensions were transferred to 1.5 mL tubes and centrifuged at 14,000 rpm for 10 min. Pellets were stored at -20 °C for later DNA extraction, and supernatants were aliquoted and stored at -80 °C until targeted metabolomics analysis.

### 2.6 Targeted metabolomics analysis

#### 2.6.1 Organic acid analysis

For organic acid analysis, samples were prepared according to a modified and previously described method (Gommers et al., 2019). 100 µL of MicroColon supernatant sample was diluted with 300 µl of 1 M perchloric acid (HClO_4_) to extract the organic acids by 5 min of sonication in a water bath and incubated for 1 h at RT. Lipids and proteins in the fecal sample were removed by centrifugation at 20,000 g for 5 min. Organic acids lactate, acetate, propionate, butyrate, formate, succinate, valerate, isovalerate and isobutyrate were determined by high-performance anion-exchange chromatography with UV and refractive index detection. 25 µl of each sample was injected on a guard column in series with 2 Rezex ROA-Organic Acid H+ Analytical Columns (Phenomenex, Torrance, CA, USA). The organic acids were eluted in isocratic mode with 5 mM sulfuric acid (H_2_SO_4_) at a flow rate of 0.60 ml/min. The column oven was held at 60 °C. Data analysis was performed with Chromeleon software v.7.3.1 (Thermo Fisher Scientific). Results were calculated using 5 concentrations of a standard mixture containing all relevant organic acids, used as a reference sample in each continuous analysis series.

#### 2.6.2 Metabolite analysis

These analyses were performed on samples from 6 donors (randomly selected). To determine free amino acids, GABA, dopamine, histamine, kynurenine, serotonin, spermidine, tryptamine and tyramine, MicroColon supernatant samples were prepared using the Kairos free amino acid kit (Waters, Milford, USA) using AcCQ tag derivatization according to the manufacturer’s instructions. For ILA, IAA, IPA, indolealdehyde (IAld) and kynurenin, MicroColon supernatant samples were extracted by adding a solution of 1 v/v% formic acid in 50 v/v% ethanol. After stirring with a magnetic stirrer for 2 h at room temperature in the dark, 1.5 ml was centrifuged. 200 µl of supernatant was transferred to an amber HPLC vial with an insert and used for reversed-phase ultra-high-performance liquid chromatography with triple-stage quadrupole tandem mass spectrometric (RP-UHPLC-TSQ-MS/MS) analyses.

RP-UHPLC-TSQ-MS/MS detection was used for quantitative analyses. A 2 μl sample was injected on a Cortecs UPLC C18, 1.6 µm, 90 Å, 2.1 x 150 mm, analytical column (Waters) thermostated at 55 °C. Metabolites were eluted at a flow rate of 0.400 ml/min with a linear gradient from A) 0.1% formic acid in 100% water to B) 0.1% formic acid in 100% acetonitrile in 9.5 minutes. The mass spectrometer comprised a triple stage quadrupole (TSQ) equipped with a heated electrospray ionization source. Analyses were carried out in the positive detection mode. MS/MS experiments were carried out by transmission of the precursor ion [M+H]^+^ in Q1 while Q3 was analyzing the product mass [M+H]^+^ of the (derivatized) metabolites (SRM mode). Data analysis was performed with Chromeleon software version 7.3.1. (Thermo Fisher Scientific). Quantitative analyses were carried out using metabolite standards (Merck and Waters). To correct for the amount of pre-digested fermented food-derived metabolites already present in MicroColon at t=0h, the delta concentrations (t20-t0) were calculated to estimate the amount of metabolites produced during the fecal fermentation.

### 2.7 Microbiome characterization

#### 2.7.1 DNA extraction

Cell pellets collected from the MicroColon experiment were thawed at 4°C and suspended in 700 µL Stool Transport and Recovery Buffer (S.T.A.R. buffer; Roche, Indianapolis, IN, USA). The suspension was transferred to 0.5 g of 0.1 mm sterilized zirconia beads in a 2.0 mL screw-cap tube. Lysis was performed in a FastPrep instrument (MP Biomedicals, Santa Ana, CA, USA) at 5.5 ms for 3 times 1 min at room temperature. Samples were then incubated at 95 °C for 15 min with shaking at 100 rpm, and then centrifuged at 16,000 g for 5 min at 4 °C. The supernatant was collected and kept on ice. The pellet was subjected to another lysis round as described above, except that only 350 µL of S.T.A.R. buffer was added. The resulting supernatant was pooled with the supernatant of the first lysis round. DNA purification was performed on the automated Maxwell instrument (Promega, Madison, WI, USA) using the Maxwell 16 Tissue LEV Total RNA Purification Kit (Promega), according to the manufacturer’s instructions. 250 µL of the supernatant was applied and 50 µL of RNAse/DNAse free water was used for elution of the DNA.

#### 2.7.2 Microbiome profiling

Microbiome profiling was achieved through shotgun metagenomics; DNA samples were shipped to Novogene (Munich, Germany). Library preparation was carried out using the Novogene NGS DNA Library Prep Set (Cat No.PT004) according to the manufacturer’s protocol. Briefly, 1 µg of genomic DNA was randomly fragmented into segments of approximately 350 bp using a Covaris ultrasonic disruptor. Fragments were end-repaired, A-tailed, ligated with index adapters, purified, and PCR-amplified. After a quality check, the libraries were pooled and then sequenced on the Illumina NovaSeq X Plus platform (Illumina, San Diego, USA) using 150 bp paired-end reads (PE150). A 300-cycle NovaSeq X Series reagent kit (Illumina) was used to support high-throughput, high-fidelity sequencing.

#### 2.7.3 Bioinformatics and statistical analysis

Sequencing reads were quality controlled using FastQC (v 0.12.1) with default parameters. Adapter trimming and paired-end merging were completed with fastp (v 0.23.4). Host-read removal was performed with Bowtie2 (v 2.5.4). With quality-controlled sequencing reads, the MetaPhlAn (v 4.0.6) workflow (Blanco-Míguez et al., 2023) was used to assign reads to species-level genome bins (SGBs). To screen for functional Gut-Brain-Modules (GBM;Valles-Colomer et al., 2019), clean paired reads were co-assembled within the metadenovo pipeline (v 1.1.0). HMMER (v 3.3.2) (Eddy, 2011) was used to search assembled contigs of >1,000 bp for GBMs. Species’ abundance estimates from MetaPhlan were placed into species-abundance tables and harmonized with metabolomic data and GBM counts in phyloseq objects (phyloseq v1.41.1).

Downstream statistical analysis on the harmonized species/GBM/metabolomic-abundance tables was performed in R (v 4.3.2), and ggplot2 was used for visuals (v 4.0.2). The vegan package was used to calculate alpha- and beta-diversity (v2.6-10). In order to remove the donor-specific signature in the microbiome counts, a multilevel analysis was performed by first applying a CLR transformation on compositional data and then decomposing the donor-specific signature using the withinVariation function from the mixOmics package (v 6.24.0). Differences in the overall microbiome were assessed by PERMANOVA using the vegan package. Differences in the abundance of microbial species, GBMs, and metabolites between test conditions were assessed using the Friedman test, including FDR correction for multiple testing (stats package v4.3.2). In case of statistical significance, Dunnet’s post-hoc test was done for pairwise comparisons of the test conditions with their control condition (blank digest control for the fermented foods, non-treated (water) control for scFOS and dextran) (package DescTools v0.99.54). Spearman correlation analysis was performed to explore associations of microbiome taxa and GBM abundances with metabolomic data.

## 3. Results

### 3.1 Pre-digestion of fermented foods resulted in hydrolysis of digestible protein and ultrafiltration reduced simple sugar content

The fermented foods were pre-digested *in vitro*, after which OPA-analysis was performed on the digests to obtain an indication of protein hydrolysis and to ensure technical performance of the digestion experiment. Clearly, levels of free amino groups measured in samples from the WPI control at the end point of digestion were increased compared to t=0 (**Figure S1**). This was as expected and demonstrates that the digestive enzymes present in the experimental conditions actively hydrolyzed protein present in the test samples. In addition, levels of free amino groups were increased after digestion of Yakult Plus in comparison to t=0. For kimchi juice the matrix seemed to interfere with the measurement and as kombucha does not contain protein, there was no hydrolysis detected (data not shown).

Ultrafiltration was performed on the digests to simulate small intestinal uptake of amino acids and mono-/di-saccharides. Sugar analysis comparing freeze-dried samples before digestion with ultrafiltered digests showed that the mono-/di-saccharides content was reduced by 28-42% (**Table S1**). The final remaining mono/disaccharide content was taken into account for dosage of the digested products into the fecal fermentation experiment (maximum of 1 mg/ml mono/disaccharides).

### 3.2 Analysis of duplicate non-treated control samples collected from the MicroColon experiment show reproducibility and technical robustness

An *ex vivo* fecal fermentation experiment using the MicroColon model, inoculated with fresh fecal material from 10 healthy adult donors, was performed. After 20 h of fermentation, culture medium pH, organic acids (including SCFA), tryptophan pathway metabolites, neurotransmitters, amino acids and microbiome composition were analyzed. In samples of the duplicate non-treated (water) control conditions of each donor (n=10), pH was slightly different between individual donor samples but very similar in duplicates (**Table S2**). Principal Component Analysis (PCA) of SCFA concentrations measured in samples collected at t=20 illustrate substantial variation across individual donors, but with duplicate samples of the same donor generally clustering closely together, indicating that the variation between donors was larger than the variation between replicates (**Figure 1A**). Similarly, a Principal Coordinate Analysis (PCoA) of Bray-Curtis similarity/dissimilarity shows that microbiome composition in duplicate samples was very similar, while variation between donors was substantial (**Figure 1B**). In addition, these results indicate that microbiome composition changed over time while individual donor signatures were maintained. These observations are consistent with shifts in the relative abundances of the most abundant microbial taxa observed over time in duplicate untreated control samples from each donor (**Figure S2)**. Within sample diversity and richness illustrated by Shannon and Richness indices slightly decreased over time, with high reproducibility for duplicate samples collected at t=20 (**Table S3).** Similarly, duplicate results for levels of 40 metabolites (organic acids, amino acids, tryptophan pathway metabolites, neurotransmitters) determined in non-treated water control samples collected at t=20 from the MicroColon experiment incubated with fecal material from 6 randomly selected donors clustered together per donor, while inter-individual variation was more substantial (**Figure S3**).

**Figure 1A.**
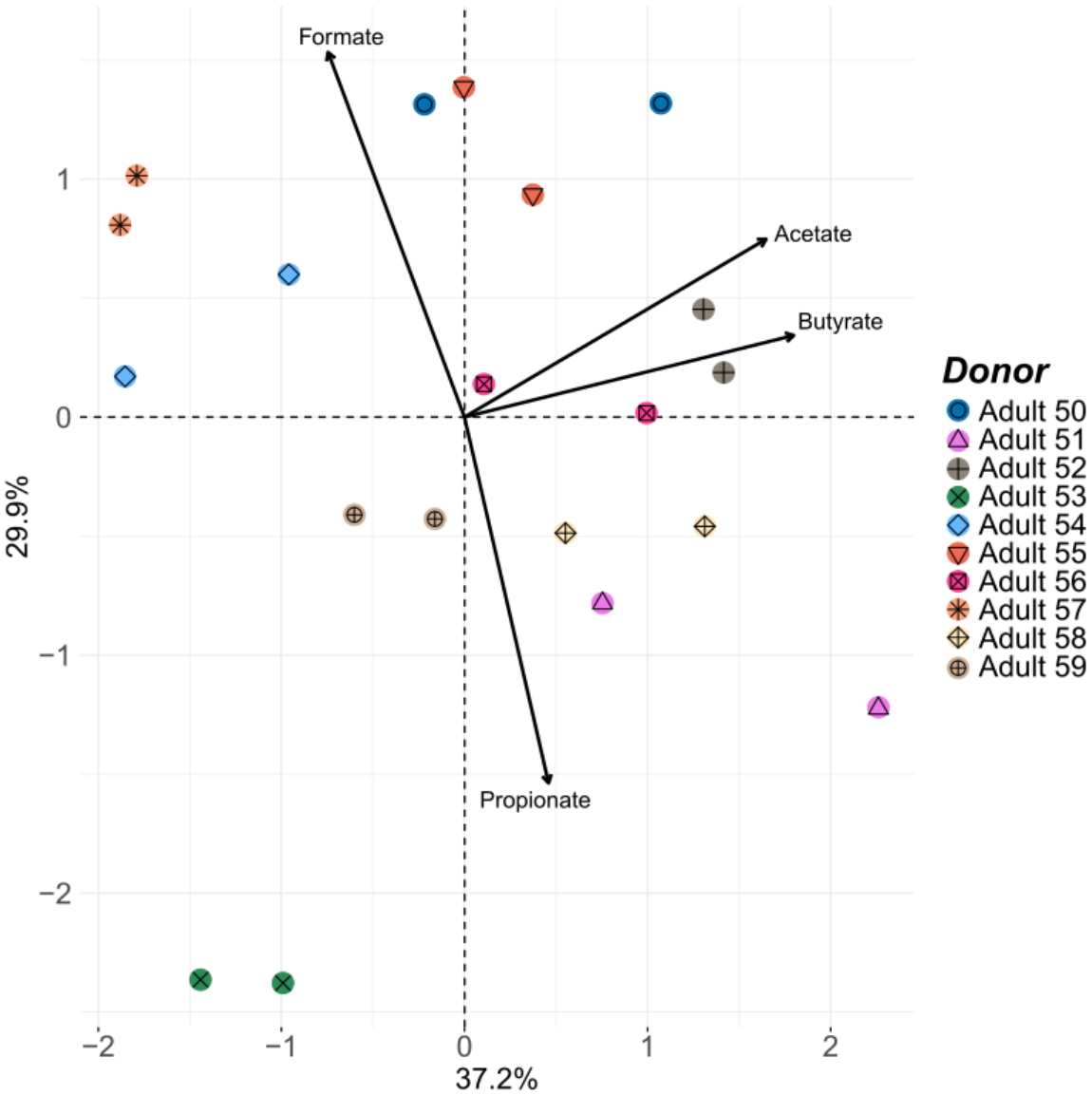
PCA based on measurements of levels of SCFA in duplicate non-treated control samples collected from MicroColon after t= 20 h of fermentation, with acetate, propionate, butyrate and formate as response variables (samples from individual donors displayed with different color coding). The results illustrate good reproducibility for the duplicates, with considerable variation between the 10 donors.

**Figure 1B.**
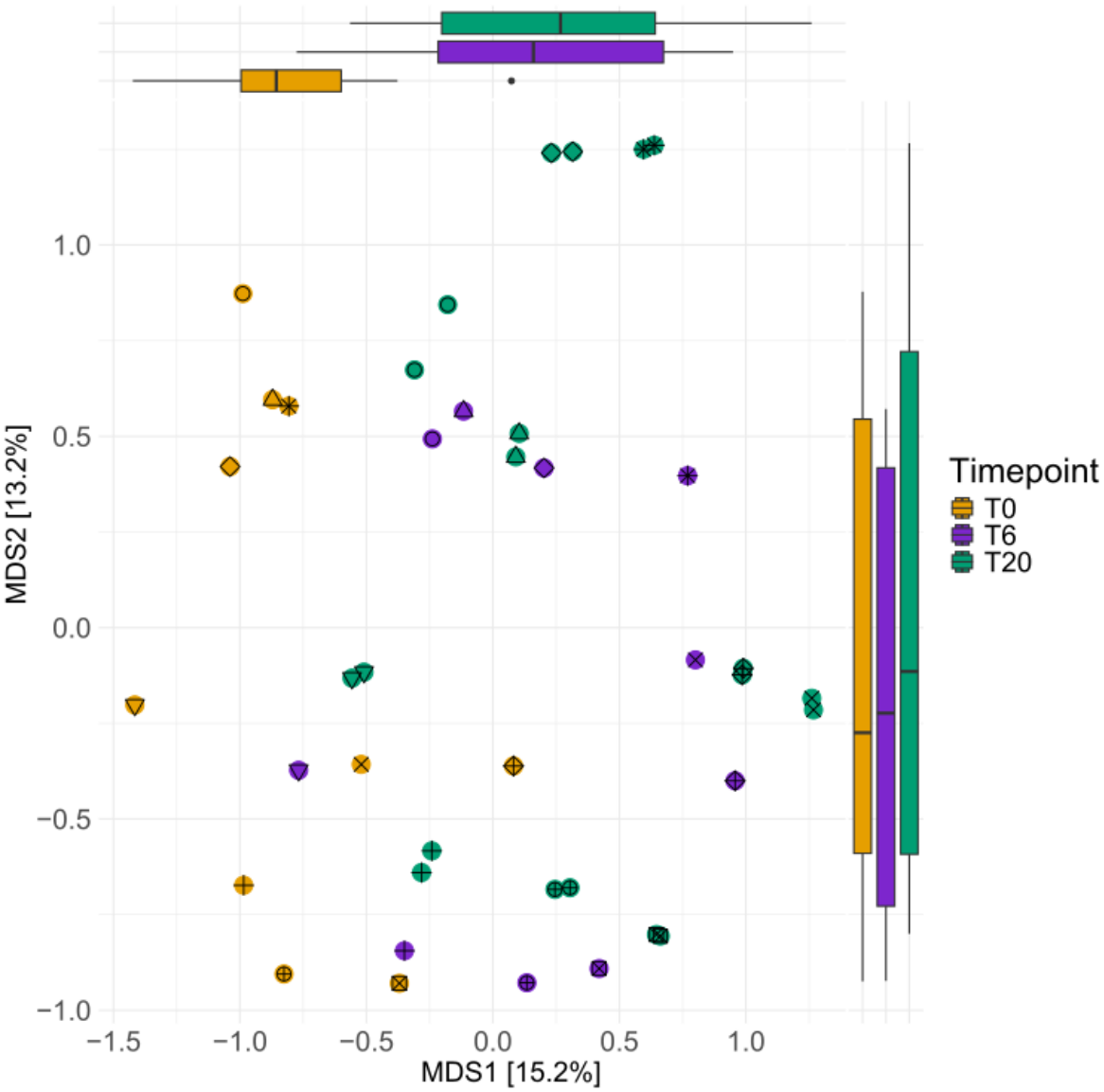
PCoA based on microbiota composition Bray Curtis distances in non-treated control samples collected at t= 0h, t= 6h and t= 20h during the fecal fermentation experiment. The results illustrate that microbiota composition changed over time. t20 samples from duplicate wells cluster together for each donor (pairs of sample symbols), while variation between donors was considerable.

### 3.3 *Ex vivo* exposure of fecal microbiota to pre-digested fermented food products and positive controls impacts microbiota composition and metabolic activity

#### 3.3.1 pH of the culture medium was lower in samples exposed to pre-digested fermented foods as compared to control conditions

During *ex vivo* fecal fermentation, the acidification of the gut-like culture medium indicates the effect of test ingredients on the overall metabolism of the gut microbiota. After 20 h of fermentation, the largest (dose-dependent) decrease in pH compared to t=0 was observed in samples exposed to scFOS (**Figure S4**). Incubation with long-chain dextran induced a slight decrease in pH, except for incubations with fecal material from two individual donors. Compared with blank digestion controls, pH in the culture medium was lower in samples exposed to the pre-digested fermented food products, indicating higher overall metabolic activity in response to the products.

#### 3.3.2 Pre-digested fermented foods induced organic acid production during fecal fermentation

Consistent with the pH results, organic acid concentrations in t20 samples were higher after incubation with the pre-digested products than under blank control conditions. Exposure to scFOS induced production of acetate (p= 0.098, for the higher test concentration) and lactate (p< 8E-9, for both concentrations) dose-dependently compared to non-treated water control conditions. To a lesser extent, this was also observed for long-chain dextran (acetate; p= 0.06, for the higher test concentration) (**Figure 2A**). Of note, responses varied between individuals (**Figure S5**). The pre-digested fermented foods generally dose-dependently resulted in higher concentrations of acetate, butyrate and propionate compared to blank digest conditions (**Figure 2A** and **Figure S5**). Butyrate levels were particularly higher after incubation with pre-digested kimchi juice (p< 0.007 for both test concentrations), but showed large variation between donors at the higher test concentration (**Figure 2B**). For pre-digested kombucha (p= 0.007, for the high test concentration) and pre-digested Yakult Plus (NS) the increase in butyrate levels was more consistent among donors. With kimchi juice, propionate levels were also significantly increased after exposure to the lower test concentration (p= 0.018), and lactate with the higher test concentration (p= 0.004).

**Figure 2A.**
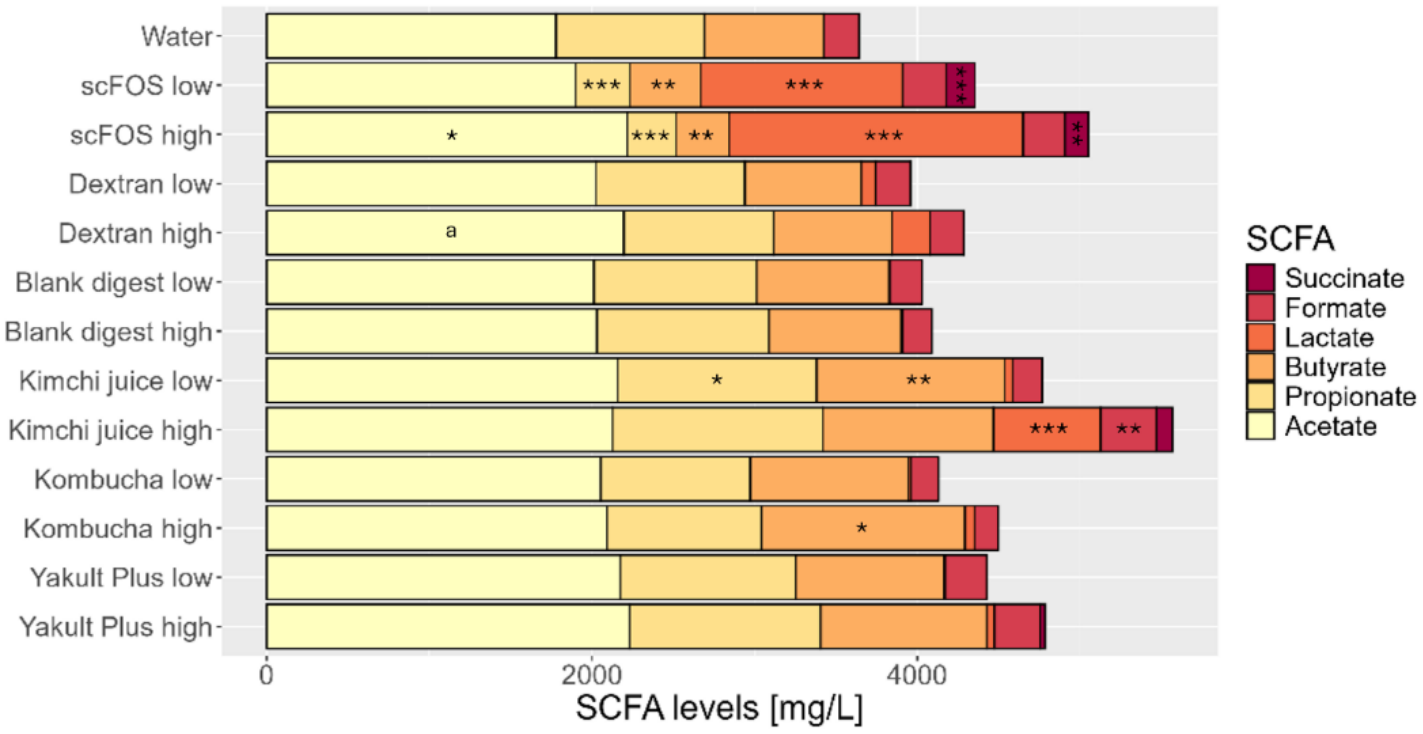
Average organic acids concentrations at t20, calculated based on samples inoculated with fecal material from all 10 donors. High/low indicates arbitrary concentrations of the test materials. Statistical significant differences compared to relevant control conditions (scFOS and dextran compared to untreated water control; kimchi juice, kombucha and Yakult Plus compared to blank digest control) are indicated by ^a^ p <0.1, * p <0.05, ** p <0.01, *** p <0.001.

**Figure 2B.**
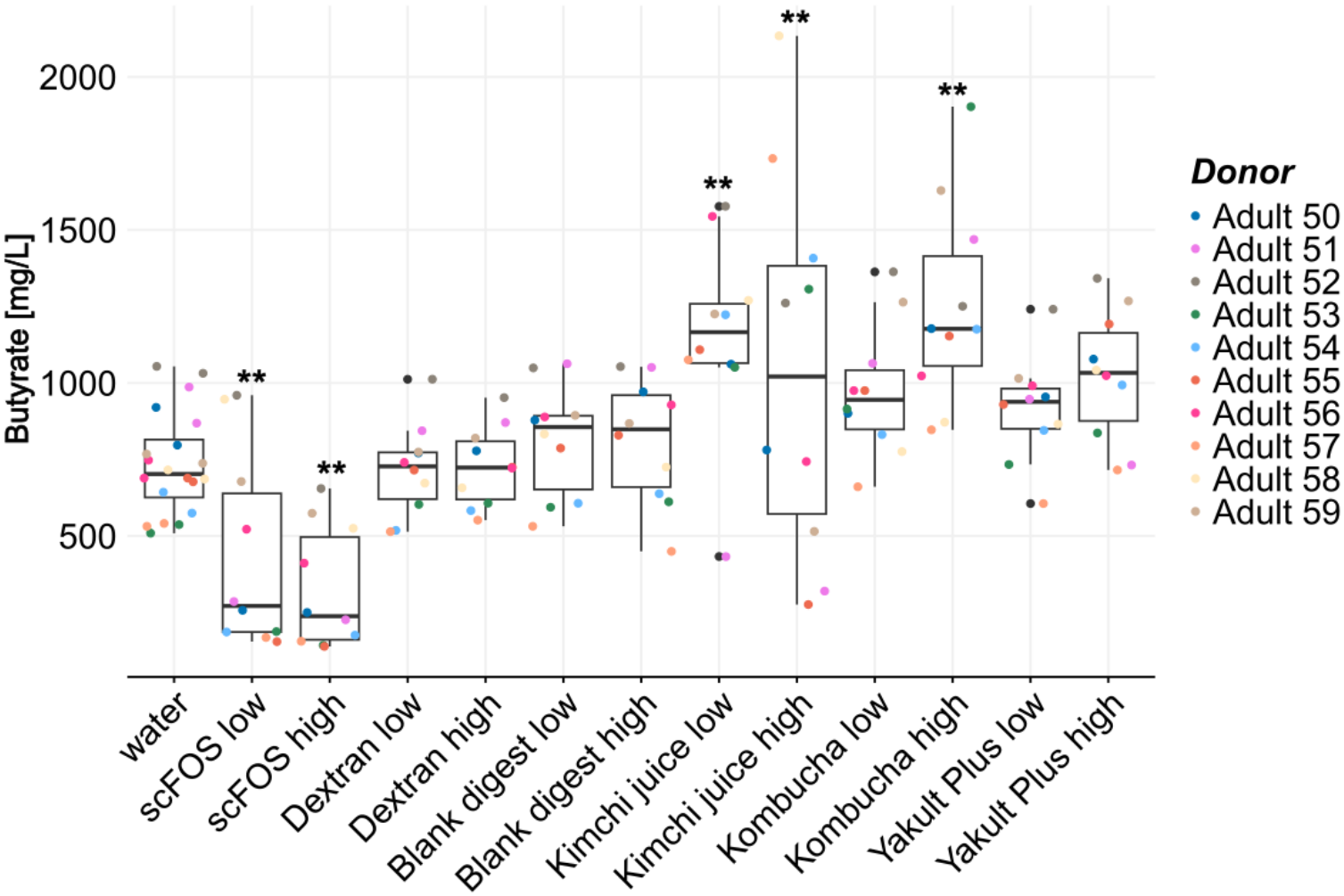
Butyrate concentrations measured in samples collected after 20h of fecal fermentation. High/low indicates arbitrary concentrations of the test materials. ** p <0.01 compared to relevant control conditions (scFOS and dextran compared with non-treated water control, pre-digested fermented foods compared with blank digest control)

#### 3.3.3 Pre-digested fermented foods induced net production of various selected microbial metabolites

Targeted metabolomics analysis was performed on selected samples from 6 donors at t=20 h and t=0 h. To correct for metabolites already present in the pre-digested fermented foods, delta concentrations (t20-t0) were calculated, reflecting the net change in metabolites consumed and produced during fecal fermentation. Pre-digested fermented foods and control conditions showed differential effects on the production of selected metabolites (**Figure 3**). Exposure to scFOS was associated with higher levels of e.g. ILA, tryptophan and GABA. Compared to the non-treated (water) control, exposure to long-chain dextran shifted microbial metabolite production in the same direction as scFOS, but less pronouncedly. The three pre-digested fermented foods were associated with higher delta concentrations of e.g. GABA, serotonin, IAA, IPA, kynurenine, and kynurenic acid, with the most pronounced effects for kimchi juice. However, considerable inter-individual variation was observed across samples inoculated with fecal material from different donors, particularly after exposure to kimchi juice, as indicated by a relatively large confidence interval (ellipse) (**Figure 3**). **Table 1** displays t20-t0 delta concentrations of selected metabolites resulting from the fecal fermentation experiment. Consistent with the PCA, this table indicates that scFOS exposure shifted the balance between tryptophan biosynthesis and degradation/utilization compared with the untreated (water) control. Specifically, tryptophan degradation/utilization was nearly balanced by biosynthesis in the scFOS-treated condition, whereas the untreated control exhibited a stronger net depletion of tryptophan. scFOS exposure also resulted in lower delta concentrations of branched-chain amino acids (BAAs), mainly of valine (p= 2.5E-5), indicating that these compounds were produced to a lower extent during exposure to scFOS as compared to blank conditions, or consumed at a greater extent. Spermidine seemed to be degraded or consumed in the non-treated water control conditions, but with scFOS net production of spermidine was observed (p= 1.2E-4). In addition, scFOS clearly induced microbial production of GABA (p= 0.004) and ILA (p= 1.8E-6), while it lowered indole production (p= 1.2E-5). Exposure to all pre-digested fermented foods stimulated GABA production during the fecal fermentations, with the most pronounced effects of kimchi juice (p= 6.2E-5), particularly in 2 of the 6 selected donor samples (data not shown). Exposure to pre-digested kimchi juice also resulted in higher net production of serotonin and kynurenine during fecal fermentation compared to blank digest conditions, while net production of indole (p= 1.6E-5) and IAld (p= 6.4E-4) was lower. Next to GABA, exposure to kombucha slightly induced net production of IPA, while resulting in lower delta levels of indole (p= 0.009). Yakult Plus, next to GABA, slightly stimulated production of IPA and kynurenine (particularly in samples incubated with fecal material from 2 specific donors) and specifically kynurenic acid (p= 0.003), while spermidine degradation/consumption was higher (p= 0.002) and – in line with the other products -net indole production was lower (p= 1.3E-4; **Table 1**).

**Figure 3.**
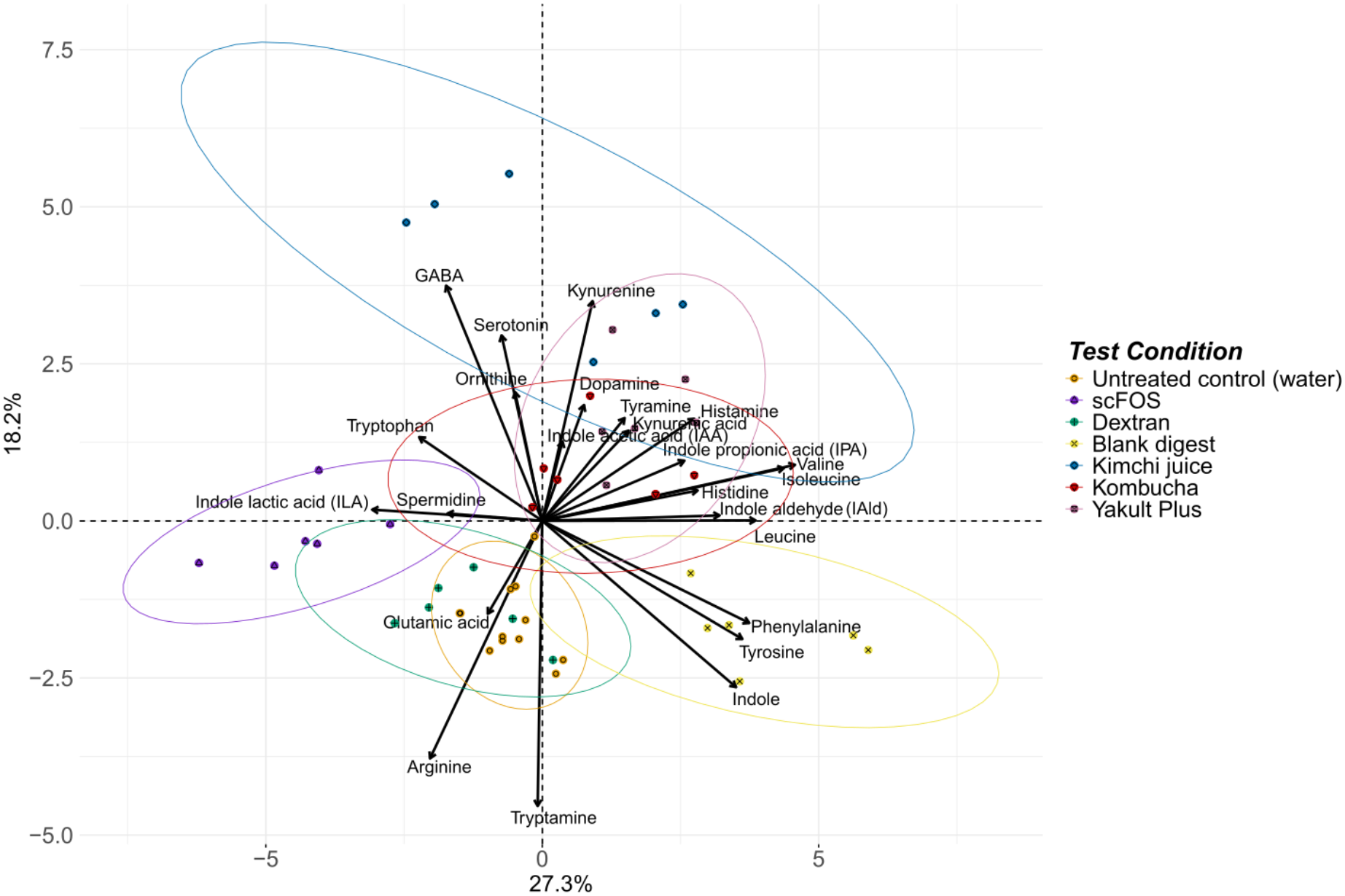
PCA of microbial metabolites in samples collected after 20h of fecal fermentation adjusted for levels at the start of the experiment t=0 (min-max scaled selected metabolites, delta t20-t0). Interindividual variation was removed prior to the ordination. Of the amino acids, only precursor amino acids of metabolites assessed in this study and branched chain amino acids (BCAA) were included.

**Table 1.** Mean delta concentrations (t=20-t=0) and corresponding standard deviations (SD) of selected metabolites measured in samples collected from the fecal fermentation experiment. Statistical significant differences compared to relevant control conditions (scFOS and dextran compared to untreated water control (blue); kimchi juice, kombucha and Yakult Plus compared to blank digest control (green)) are indicated by ^a^ p <0.1, * p <0.05, ** p <0.01, *** p <0.001. Amino acids that are no precursor of other assessed metabolites were excluded from the table. Negative delta values (mainly for tryptophan and glutamic acid) indicate that degradation/utilization was higher than biosynthesis during the experiment. For blank digest control conditions, delta values were estimated using the t0 water control, therefore values may be an overestimation as amino acid levels in the blank digest at t0 would be expected to be higher compared to water control conditions.

| **Metabolite (µg/L; delta t20-t0)** | **Untreated control (water)** |  | **scFOS** |  | **Dextran** |  | **Blank digest** |  | **Kimchi juice** |  | **Kombucha** |  | **Yakult Plus** |  |
|  | **Mean** | **SD** | **Mean** | **SD** | **Mean** | **SD** | **Mean** | **SD** | **Mean** | **SD** | **Mean** | **SD** | **Mean** | **SD** |
|---|---|---|---|---|---|---|---|---|---|---|---|---|---|---|
| Dopamine | 16 | 17 | 4 | 1 | 5 | 4 | 3 | 2 | 23 | 17 | 11 | 4 | 15 | 21 |
| GABA | -49 | 1267 | 130457<sup>**</sup> | 48897 | -554 | 1650 | 1857 | 4573 | 216617<sup>***</sup> | 175890 | 75294 | 55420 | 53018 | 60085 |
| Histamine | 7929 | 12168 | 4303 | 8152 | 8798 | 13060 | 19560 | 30570 | 19224 | 17775 | 16925 | 26172 | 16870 | 25259 |
| Indole | 20034 | 3276 | 1517<sup>***</sup> | 1467 | 14815 | 5070 | 27916 | 8603 | 9384<sup>***</sup> | 10006 | 18423<sup>**</sup> | 6009 | 11450<sup>***</sup> | 6953 |
| Indole acetic acid (IAA) | 30 | 32 | 34 | 16 | 29 | 32 | 27 | 17 | 32 | 8 | 25 | 8 | 48 | 25 |
| Indole aldehyde (IAld) | 7 | 2 | 2 | 3 | 11 | 3 | 34 | 4 | 3<sup>***</sup> | 5 | 21 | 5 | 40 | 30 |
| Indole lactic acid (ILA) | 45 | 15 | 1463<sup>***</sup> | 1204 | 312 | 584 | 51 | 9 | 280 | 182 | 106 | 43 | 163 | 77 |
| Indole propionic acid (IPA) | 533 | 139 | 346 | 366 | 543 | 94 | 577 | 210 | 644 | 472 | 899 | 341 | 721 | 194 |
| Kynurenic acid | 5 | 2 | 4 | 1 | 7 | 1 | 8 | 1 | 6 | 2 | 15 | 3 | 44<sup>**</sup> | 36 |
| Kynurenine | 22 | 17 | 62 | 17 | 30 | 25 | 71 | 29 | 168<sup>a</sup> | 118 | 87 | 84 | 113 | 95 |
| Serotonin | 137 | 68 | 674 | 333 | 145 | 73 | 153 | 95 | 2228<sup>a</sup> | 3399 | 382 | 1135 | 510 | 1292 |
| Spermidine | -998 | 567 | 577<sup>***</sup> | 285 | -52<sup>*</sup> | 776 | 135 | 459 | -251 | 1041 | -78 | 670 | -1487<sup>**</sup> | 567 |
| Tryptamine | 6 | 2 | -4 | 3 | 0 | 2 | 7 | 8 | -138 | 54 | -52 | 6 | -42 | 10 |
| Tyramine | 659 | 1636 | 80 | 70 | 26 | 147 | 351 | 1005 | 1985 | 3734 | 277 | 656 | 1386 | 3035 |
| Tryptophan | -28362 | 4701 | -1330 | 5507 | -25677 | 6842 | -22875 | 13208 | -11521 | 26209 | -41701 | 18428 | -32228 | 30771 |
| Isoleucine | 32949 | 9288 | 17865 | 1549 | 39620 | 14345 | 137638 | 21068 | 77154<sup>***</sup> | 23084 | 78950<sup>***</sup> | 20983 | 84870<sup>***</sup> | 19536 |
| Leucine | 79458 | 25580 | 32243 | 9539 | 76986 | 33771 | 257075 | 60705 | 138583<sup>**</sup> | 80712 | 124255<sup>***</sup> | 66672 | 86759<sup>***</sup> | 72242 |
| Valine | 96449 | 21944 | -1455<sup>***</sup> | 9755 | 46717<sup>a</sup> | 25387 | 197564 | 42929 | 142852<sup>*</sup> | 37666 | 106209<sup>***</sup> | 44484 | 155048<sup>*</sup> | 32021 |
| Glutamic acid | -261064 | 1951 | -226964 | 37531 | -260590 | 1667 | -262820 | 1352 | -433497 | 308261 | -283461 | 3143 | -278963 | 14612 |
| Histidine | -4077 | 17684 | -729 | 10714 | -1607 | 17279 | 43575 | 52349 | 16559 | 43945 | 14723 | 37001 | 22888 | 47185 |
| Ornithine | -4395 | 18435 | 28979 | 40210 | 17715 | 47674 | 14236 | 66370 | 60553 | 84554 | 26433 | 64725 | 30940 | 63170 |
| Phenylalanine | 54662 | 19385 | 7683<sup>a</sup> | 6627 | 43170 | 20028 | 159988 | 39094 | 36600<sup>***</sup> | 52640 | 41404<sup>***</sup> | 38468 | 46598<sup>***</sup> | 41932 |
| Tyrosine | 61884 | 16052 | 15965 | 6040 | 52540 | 18373 | 171667 | 40560 | 36437<sup>***</sup> | 56476 | 48130<sup>***</sup> | 40659 | 51526<sup>***</sup> | 41270 |

Regarding comparison of specifically amino acid levels measured at time points t=0 and t=20, it should be noted that metabolite concentrations at t=0 for blank digest conditions were not determined; instead, delta values were estimated based on concentrations measured in non-treated water control conditions at t=0. Therefore, delta values of amino acids are likely overestimated, as amino acid concentrations would be expected to be higher in the blank digest samples at t=0 compared to blank water control conditions. Since results for the pre-digested fermented food materials need to be compared to blank digest control conditions, exact delta values displayed here may not be completely accurate.

#### 3.3.4 Ex vivo exposure to fermented foods and scFOS had an impact on fecal microbiome composition

Shotgun metagenomics analyses were performed on samples collected after t=20 h of fecal fermentations (inoculated with fecal material from the 10 individual donors) exposed to the higher test concentration of pre-digested fermented food products. In addition, as described above, samples collected at t=0 and t=6h from the non-treated water control conditions were analyzed to track changes in microbiota composition over time. Within-sample diversity was analyzed by richness and Shannon diversity index. Exposure to scFOS significantly lowered Shannon diversity (p= 1.2E-8) compared to the untreated water control, but not richness **(Figure S6**), in line with specific and strong stimulation of bifidobacteria abundance (see below). Exposure to long chain dextran and the pre-digested fermented food products had little to no effect on these diversity indices.

A PCoA was performed on gut microbiota composition determined in all samples (t=0, t=6 and t=20). Samples primarily cluster by the donor of the fecal material, indicating a highly donor-specific composition (**Figure S7**). This observation was confirmed by PERMANOVA, where donor explained 69% of the variation in microbiome composition (p= 0.001), while exposure to the specific test materials explained 16% (p= 0.001). This warranted removing donor-specific variation from the sample analyses, after which a clear overall significant effect of the test materials was observed (36% explained, p=0.001). Exposure to scFOS during *ex vivo* fecal fermentations was associated with the highest relative abundances of *Bifidobacterium*, while exposure to pre-digested kimchi juice was associated with product-specific taxa that likely originated from the fermented food product, such as *Companilactobacillus* and *Latilactobacillus* (**Figure 4**).

**Figure 4.**
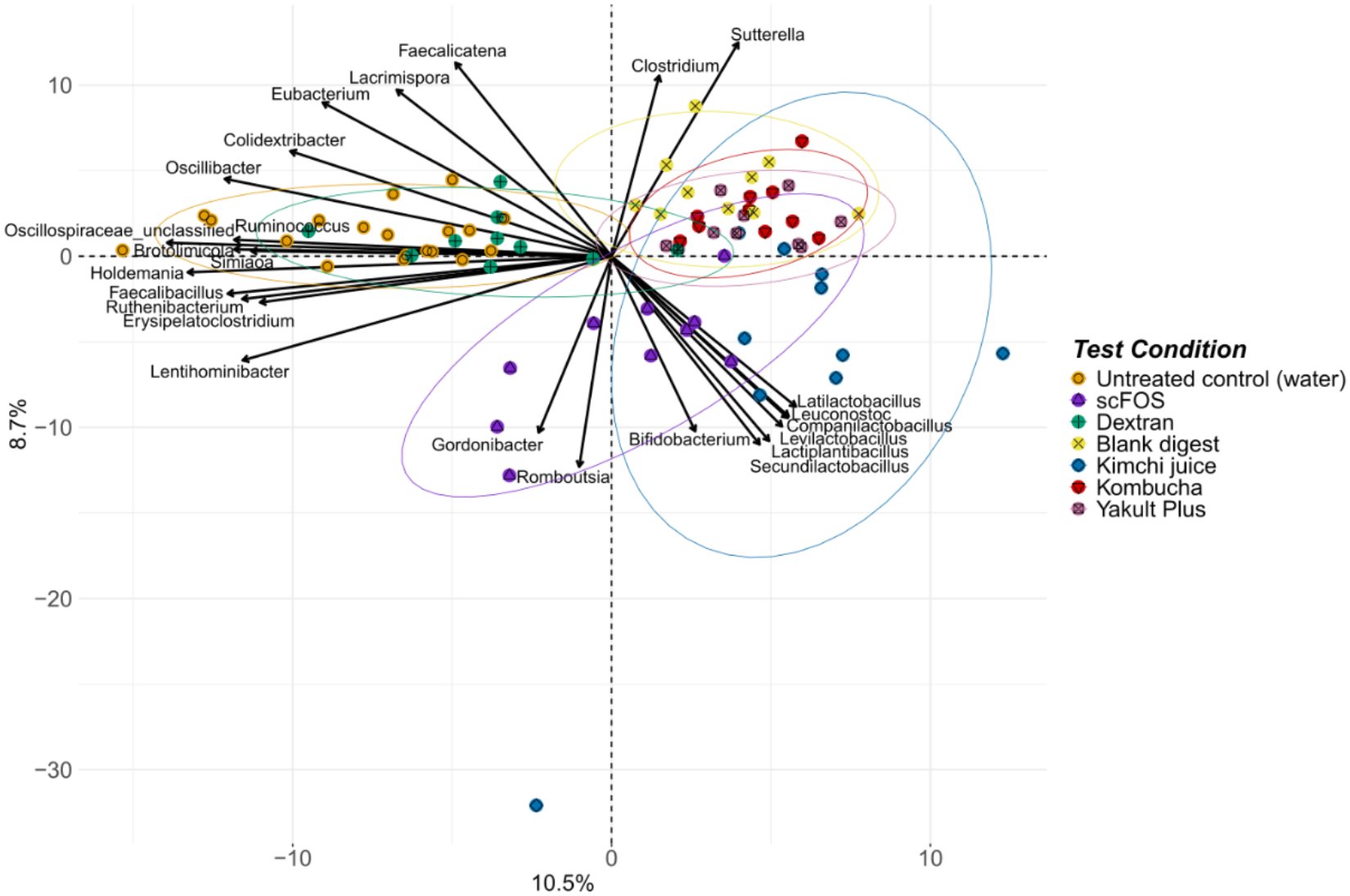
PCA based on microbiota composition determined in samples collected at t=20h after fecal fermentation. Data are displayed on genus level, interindividual variation was removed prior to the ordination. The results illustrate associations of relative abundances of bacterial taxa present in the fecal fermentation with exposure to pre-digested fermented foods products and controls. PERMANOVA indicate an overall significant effect of the test materials; variation explained 36%, p= 0.001.

Analysis of the most abundant taxa showed that exposure to the prebiotic scFOS increased *Bifidobacterium* relative abundance, as expected, while exposure to long-chain dextran had only a modest bifidogenic effect. Slight differences in other taxa could be observed between samples from fecal fermentations after exposure to pre-digested fermented foods as compared to the blank digest control (**Figure S8**). Among samples inoculated with fecal material from the individual donors, inter-individual differences were observed in response to exposure to the pre-digested fermented food products, for example differences in the magnitude of stimulation of relative abundance of *Bifidobacterium* by exposure to scFOS, long-chain dextran and pre-digested kimchi juice (**Figure S9**). Statistical analysis pointed out that the relative abundance of some fecal microbiome members increased or decreased significantly upon exposure to the pre-digested fermented food products. The most relevant findings are displayed in **Figure 5**. The relative abundance of *Bifidobacterium* was statistically significantly higher in samples collected from fecal fermentation after exposure to scFOS as compared to the untreated water control (p< 3.3E-16), while the relative abundance of *Bacteroides* was significantly reduced (p= 0.003). *Bacteroides* relative abundance was also significantly lower in samples after exposure to pre-digested Yakult Plus (p= 0.025) compared to digest blank conditions. The relative abundances of typical butyrate-producing taxa *Anaerobutyricum* (species *A. hallii* and *A. soehngenii*), *Anaerostipes hadrus,* and *Faecalibacterium prausnitzii* were significantly different after exposure to pre-digested fermented food products. *A. hadrus* had a higher relative abundance with kimchi juice (p= 0.003), kombucha (p= 0.006) and Yakult Plus (p= 2.7E-6). The relative abundance of *Anaerobutyricum* spp. was slightly higher in samples collected after exposure to pre-digested kombucha (NS) and kimchi juice (p= 6.6E-5), the latter reflecting substantial variation between donors. *F. prausnitzii* relative abundance was slightly, although not significantly, lower after exposure to Yakult Plus, but was significantly lower after exposure to pre-digested kimchi juice (p= 1.5E-4). Increased butyrate production after exposure to pre-digested kimchi juice might partly be due to increased relative abundance of *A. hadrus* and *Anaerobutyricum.* After exposure to pre-digested Yakult Plus, the relative abundance of e.g. *Fusicatenibacter saccharivorans* (p= 0.007) and *Blautia wexlerae* (p= 0.043) also increased significantly (data not shown).

**Figure 5.**
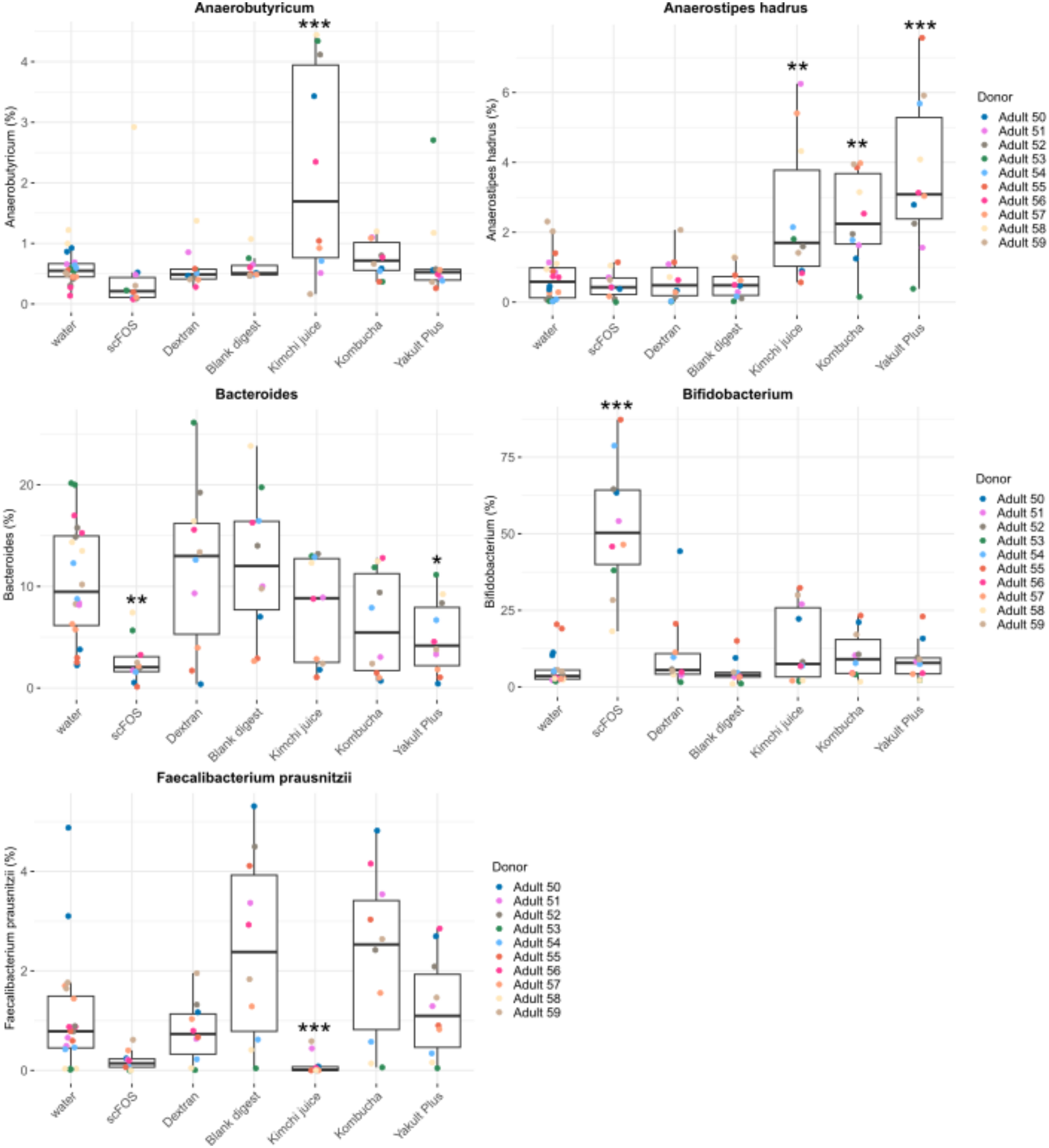
Relative abundance of *Anaerobutyricum, Anaerostipes hadrus, Bacteroides, Bifidobacterium,* and *Faecalibacterium prausnitzii* detected in fecal fermentations at t=20h. Selected boxplots represent most relevant taxa that were modulated by exposure to the pre-digested fermented foods. Statistical significant differences compared to relevant control conditions (scFOS and dextran compared to untreated water control; kimchi juice, kombucha and Yakult Plus compared to blank digest control) are indicated by * p <0.05, ** p <0.01, *** p <0.001.

Relative abundance of bacterial species specifically present in the fermented food products was also found to be significantly different across samples collected from the fecal fermentation experiment. The detected species may partly have been non-viable during fecal fermentation, while others were possibly alive and potentially active, as indicated by variation in relative abundance between donor samples (**Table S4**). *Lacticaseibacillus paracasei* was solely detected in samples after exposure to pre-digested Yakult Plus (p< 5.4E-14), and was most likely in a viable state during fecal fermentation, as plating (CFU analysis) indicated survival after pre-digestion, ultrafiltration and freeze drying (data not shown). Several kimchi juice-associated species were solely detected in the t20 samples with kimchi juice, such as *Companilactobacillus* spp., *Lactiplantibacillus* spp*, Latilactobacillus* spp., *Leuconostoc* spp., and *Levilactobacillus* spp., with low relative abundances and variation between samples inoculated with fecal material from different donors (p<2.4E-2). For kimchi juice test material, microbial viability after digestion, ultrafiltration and freeze-drying was assessed by exploratory flow cytometry and indicated that various microorganisms from the kimchi juice may possibly still have been viable during the fecal fermentation experiment (data not shown). Kombucha as a filtered product did not contain live microbes (data not shown).

#### 3.3.5 Fermented foods and scFOS modulated the metabolic potential of the fecal microbiome

Fecal microbiome genetic functionality was investigated by determining the relative abundances of GBMs, previously published by Valles-Colomer et al. (Valles-Colomer et al., 2019). These modules focus on microbial genes and metabolic pathways that influence the microbiota-gut-brain axis. Additionally, they include metabolic pathways associated with general gut health such as SCFA and tryptophan pathway metabolism. Similar to microbial composition, a donor-specific signature was also associated with the metabolic potential of the microbiome (50% variation explained, p= 0.001). The variation explained by donor was lower than that explained by donor in taxonomic composition, which may reflect functional redundancy among gut microbial species. PERMANOVA indicated a significant effect of exposure to the test materials on fecal microbiota functionality both before and after removal of interindividual variation from the ordination (25% and 47% of variation explained respectively, both p= 0.001). Further, statistical analysis pointed out that scFOS exerted the most pronounced impact on the specific Gut Brain Modules analyzed. For example, the results indicated that exposure to scFOS during fecal fermentations resulted in an induction of Kynurenine synthesis (p= 1.65E-9) and Tryptophan synthesis (p= 3.8E-8) pathways, while e.g. Acetate synthesis I, Acetate synthesis II, Acetate synthesis III, Butyrate synthesis II and GABA synthesis III representation were lower compared to the untreated water control (all p< 0.01). In samples collected after 20 h of fecal fermentation with exposure to pre-digested Yakult Plus, Propionate synthesis I was significantly higher compared to the blank digest control (p= 0.006). Exposure to long-chain dextran, pre-digested Kimchi juice and pre-digested kombucha did not result in any statistically significant differences in individual GBMs.

### 3.4 Correlation analyses of microbial species and metabolites identify biologically relevant relationships

To find potential explanations for changes in the microbial metabolome after fecal fermentation, metabolite concentrations were correlated with microbiome relative abundances of taxa and GBMs.

Regarding SCFA, butyrate concentrations were positively correlated with relative abundances of typical butyrate-producing species *A. hadrus* (r= 0.50; p= 5.2E-5), *Agathobaculum butyriciproducens* (r= 0.40; p= 0.002) and *Faecalibacterium prausnitzii* (r= 0.34; p= 0.011) (**Figure 6A**). Butyrate concentrations were not significantly correlated with GBM Butyrate synthesis pathways. Acetate concentration tended to be positively correlated with the relative abundance of the Acetate synthesis IV pathway (r= 0.20, p= 0.095) (**Figure S10**). Propionate was strongly correlated with the relative abundance of e.g. *Clostridium fessum* (r= 0.40, p= 0.002). In addition, the relative abundance of several *Bacteroides* spp. and *Parabacteroides* spp. was positively correlated with levels of propionate, but negatively correlated with succinate concentrations (**Figure 6A**). Furthermore, propionate concentrations were positively correlated with the relative abundance of the Propionate synthesis II pathway (r= 0.42, p= 2.6E-4) and Propionate synthesis III (r= 0.53, p= 1.2E-6), while they tended to be negatively correlated with Propionate degradation I (r= -0.21, p= 0.089). Succinate levels were negatively correlated with Propionate synthesis II and III (**Figure S10**), with the latter pathway converting succinate to propionate. Lactate concentration was positively correlated with the relative abundance of *Bifidobacterium longum* (r= 0.37, p= 0.005) and *Bifidobacterium adolescentis* (r= 0.31, p= 0.02), which are known lactate producers (**Figure 6A**). On the other hand, lactate levels were negatively correlated with multiple other species, which may suggest that these bacteria use lactate as a substrate (cross-feeding) and convert it to e.g. butyrate or propionate. Lactate conversion pathways are not included in the set of GBMs and were therefore not assessed. The species correlated most strongly with formate was *E. coli* (r= 0.34, p= 0.010), a well-known formate producer via mixed-acid fermentation.

**Figure 6.**
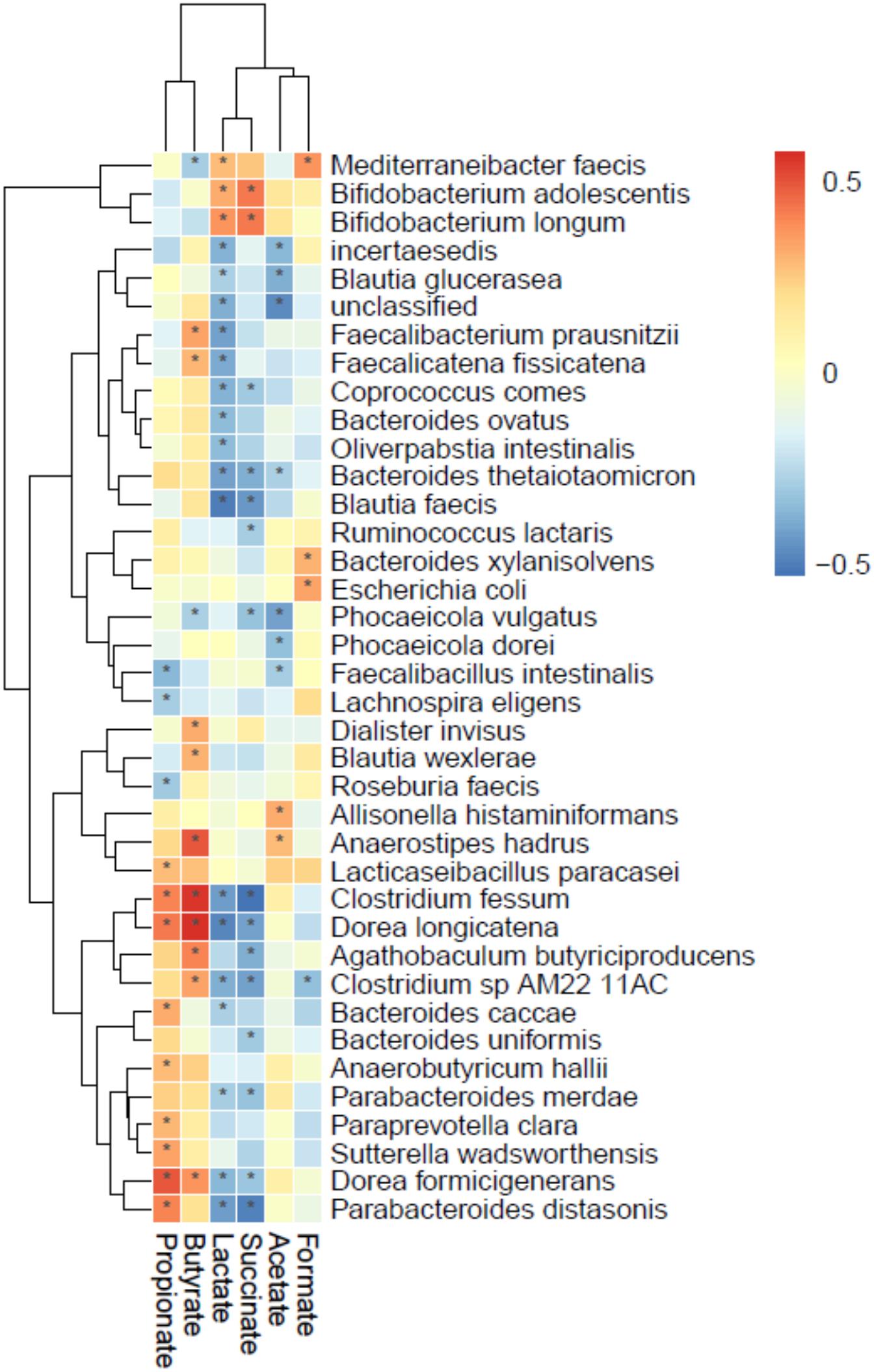
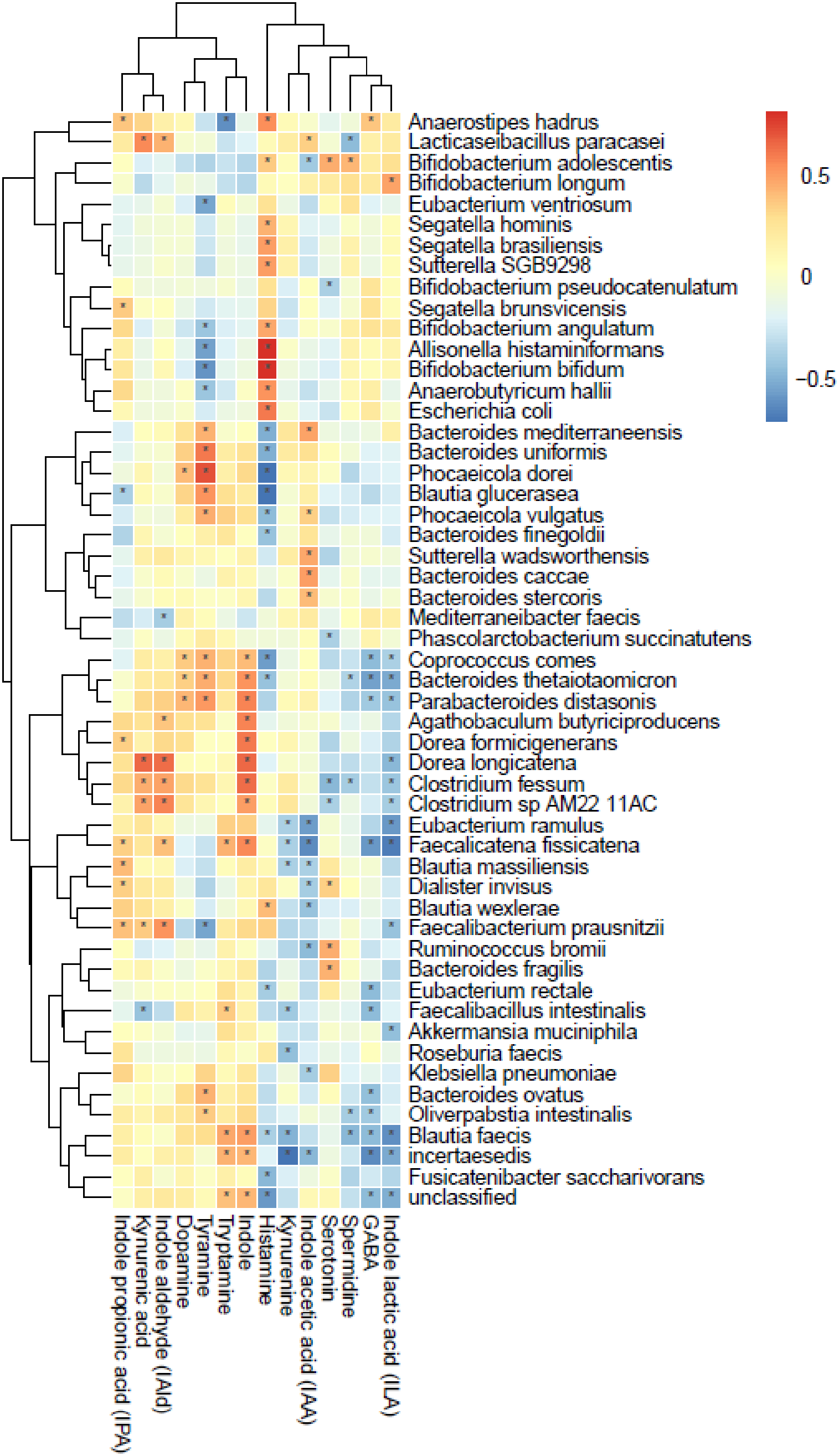
Correlations of taxa relative abundances with metabolite concentrations determined in samples collected after fecal fermentation exposed to pre-digested fermented foods and controls. Correlations with r >0.2, or r <-0.2, and with p <0.05 (indicated by an asterisk) for at least one correlation in a row are shown. Only taxa with a sample prevalence of at least 10% were included in the analysis. **A**: Heatmap displaying associations between levels of SCFA with relative abundances of bacterial species (data based on analyses of samples inoculated with fecal material from all n= 10 donors) **B**: Heatmap displaying associations between delta metabolite concentrations (t=20-t=0) (without precursor amino acids) and relative abundance of bacterial species (based on analyses of samples inoculated with fecal material from n= 6 donors)

Regarding associations between levels (delta concentrations t=20-t=0) of selected metabolites and relative abundance of bacterial taxa, the heatmap in **Figure 6B** shows two main clusters of metabolites on the x-axis and two main clusters of species on the y-axis, of which the bottom cluster is characterized by e.g. *Eubacterium* spp., *Ruminococcus* spp., *Blautia* spp., and *Lachnospira* spp. This cluster includes negative correlations with the cluster of metabolites on the right, such as IAA, GABA, ILA and histamine. The top main cluster of species is, for a large part, characterized by e.g. *Bacteroides* spp. and *Bifidobacterium* spp., and mainly shows (strong) positive correlations with the metabolites cluster on the left, such as indole, IPA, IAld, kynurenic acid and tryptamine. More specifically, histamine levels were positively correlated with the relative abundance of *E. coli* (r = 0.61, p = 1.1E-4) and with the relative abundance of the lowly abundant and lowly prevalent *Allisonella histaminiformans* (r = 0.82, p = 2.5E-10). In line with this finding, levels of precursor histidine were negatively correlated with the relative abundance of *Allisonella histaminiformans* (r= -0.79, p= 4.1E-9). This species was excluded from the main analysis as visualized in **Figure 6B** because of its low prevalence among the samples. GABA concentrations were positively correlated with relative abundance of many *Lactobacillaceae* spp. that were only detected in test conditions with exposure to pre-digested kimchi juice, but which were excluded from the heatmap in **Figure 6B** because of their low prevalence in the dataset.

Regarding GBMs and metabolites, levels of GABA were positively correlated with the relative abundance of GABA synthesis II (ADC pathway) (r= 0.37, p= 0.026) (**Figure S11**). Levels of dopamine were positively correlated with relative abundance of some *Parabacteroides/Bacteroides* species. For the biogenic amines tryptamine, tyramine, and spermidine, we found positive correlations between tyramine levels and the relative abundance of *Bacteroides* spp. and *Phocaeicola dorei* (**Figure 6B**), and between spermidine levels and *B. adolescentis* (r = 0.43, p = 0.014). For indoles, several significant correlations were found. Levels of indole were positively correlated with the relative abundance of *Clostridium fessum* and *Clostridium* sp AM22 11AC (r= 0.64, p= 3.1E-5; r= 0.51, p= 0.002, respectively) and *Bacteroides thetaiotaomicron* (r= 0.54, p= 8.9E-4). Levels of IAA were positively correlated with the relative abundance of *Bacteroides caccae* (r= 0.51, p= 0.002), and ILA concentrations were positively correlated with the relative abundance of *B. longum* (r= 0.49, p= 0.004). IPA levels were positively correlated with e.g. *Clostridium fessum* and *Clostridium* sp AM22 11AC. Unexpectedly, for serotonin levels, a negative correlation with the relative abundance of the Serotonin synthesis II pathway was found (r= -0.54, p= 3.5E-4) (**Figure S11**). Kynurenic acid was positively correlated with GMB Kynurenine degradation (r= 0.31, p= 0.067), and negatively correlated with Kynurenine synthesis (r= -0.34, p= 0.042). We did not find statistically significant correlations between several other metabolites included in the analysis and their corresponding GBMs, such as histamine and Histamine synthesis/degradation GMBs.

## 4. Discussion

The gut microbiota plays a central role in mediating the physiological effects of diet by participating in the breakdown and transformation of dietary components and by generating signals that influence the function of multiple host organ systems (Sanz et al., 2025). Within the last decade, there has been increased interest in the effect of fermented foods on health and disease, including associations with metabolic syndrome and the gut-microbiota-brain axis (Balasubramanian et al., 2024; Chan et al., 2024; Sampsell et al., 2025; Schneider et al., 2025; Valentino et al., 2024; Wei et al., 2025).

### 4.1 Integrated *in vitro* digestion and fecal fermentation as a screening platform for fermented foods

In this study, we applied an integrated *in vitro* upper gastrointestinal digestion and *ex vivo* fecal fermentation platform to investigate how fermented foods modulate gut microbiota composition and metabolic activity. This approach addresses an important methodological challenge in fermented food research: products consumed by humans do not reach the colon in their original form, but are first exposed to oral, gastric and small intestinal digestion, followed by absorption of readily available digestion products. The use of an INFOGEST-based digestion procedure therefore increases physiological relevance by approximating upper gastrointestinal processing before colonic fermentation (Brodkorb et al., 2019; Minekus et al., 2014; Mulet-Cabero et al., 2020). The subsequent ultrafiltration step reduced the amount of small digestion breakdown products, which would be absorbed in the small intestine under physiological conditions, thereby enriching a fraction most likely to reach the colon and interact with the resident microbiota.

The MicroColon model used in this study provides a reproducible and scalable *ex vivo* fermentation platform to assess these interactions across multiple individual donor microbiota. Fecal fermentation models are widely used to study diet–microbiota interactions because they allow standardized comparison of ingredients under controlled conditions, while preserving key features of microbial fermentation capacity (Payne et al., 2012; Venema & van den Abbeele, 2013; Verhoeckx et al., 2015; Williams et al., 2015). In the present study, duplicate non-treated control fermentations reproducibly produced the same metabolite and microbiome profiles, whereas interindividual differences between donors were substantially larger. This indicates that the platform combines technical reproducibility with preservation of donor-specific microbiota signatures, which is important because interpersonal microbiome variation is a major determinant of dietary responses *in vivo* (Johnson et al., 2019; Smits et al., 2016).

The inclusion of scFOS as a positive prebiotic control further supports the biological validity of the platform. The strong bifidogenic effect of scFOS, together with increased acidification and organic acid production, is consistent with the well-established selective fermentation of fructo-oligosaccharides by bifidobacteria and their stimulation in both *in vitro* and *in vivo* settings. The fact that long-chain dextran induced more modest and distinct effects suggests that the responses observed for fermented foods were not simply attributable to generic carbohydrate or exopolysaccharide fermentation. Together, these findings support using this integrated digestion–fermentation approach as an early-stage screening platform to compare complex foods and generate mechanistic hypotheses for subsequent host-cell or human intervention studies.

### 4.2 Fermented foods stimulated microbial activity and organic acid production

Pre-digested fermented foods induced increased acidification of the culture medium and higher organic acid concentrations compared with the corresponding blank digestion control, indicating stimulation of microbial metabolic activity. This is in line with the broader view that fermented foods may influence host physiology not only by delivering live microbes or fermentation-derived compounds, but also by providing substrates that are further metabolized by the gut microbiota (Leeuwendaal et al., 2022; Marco et al., 2017; Mukherjee et al., 2024; Valentino et al., 2024). The overall pattern observed here is consistent with emerging evidence that fermented foods can influence the gut ecosystem through a combination of food-associated microorganisms, fermentation-derived compounds and substrates that are subsequently metabolized by endogenous gut microbes. Human intervention studies and recent reviews report changes in gut microbial composition and function following consumption of fermented dairy and plant-based foods, although the direction and magnitude of effects vary considerably between products and study populations (Chan et al., 2024; Leeuwendaal et al., 2022; Schneider et al., 2025; Stiemsma et al., 2020). The recovery in our model of several of these previously reported response domains—product-associated microorganisms, changes in resident taxa and increased organic acid formation—underscores the biological relevance of the versatile digestion–MicroColon screening approach, while allowing individual products and donor-dependent responses to be compared under standardized conditions.

In this study, the actual production or consumption of SCFAs could not be fully determined due to the fact that concentrations at timepoint t=0 were not measured. The pre-digested and filtered fermented foods likely contained low levels of organic acids, but the t20 values largely represent the organic acids produced during fecal fermentation. A central observation was the increase in levels of acetate, propionate and butyrate, particularly after 20 hours of fecal fermentations with pre-digested kimchi juice, and to a lesser extent with pre-digested kombucha and Yakult Plus, compared to the corresponding blank digestion controls. SCFAs are key microbial metabolites with established roles in host physiology.

Butyrate is an energy source for colonocytes and contributes to epithelial barrier function, including tight junction assembly and transepithelial resistance (Peng et al., 2009). SCFAs also regulate immune responses through GPCR signaling and HDAC inhibition, thereby linking microbial fermentation to mucosal and systemic immune modulation (Dalile et al., 2019; Gong et al., 2021; Silva et al., 2020). The observed increase in butyrate levels is therefore relevant not only for gut health and immunity, but also for gut–microbiota–brain communication, given the proposed role of SCFAs in neuroimmune signaling, microglial regulation and appetite-related pathways (Dalile et al., 2019; Silva et al., 2020).

Changes in SCFA concentrations have also been reported in studies of fermented-food consumption, although results are heterogeneous and depend on the product, study design and whether SCFAs were measured in feces, plasma or experimental fermentation systems. Reviews of human intervention studies describe altered acetate, propionate and/or butyrate following consumption of products such as fermented milk, yogurt, kefir, kimchi and other fermented plant foods, but these studies emphasize that consistent product-specific conclusions cannot yet be drawn (Leeuwendaal et al., 2022; Stiemsma et al., 2020). SCFAs are also among the principal candidate mediators through which fermented foods may influence microbiota–gut–brain communication (Balasubramanian et al., 2024; Schneider et al., 2025). Thus, the increase in all three major SCFAs in the present model, particularly the pronounced butyrate response to kimchi juice, is concordant with the functional effects proposed in the literature and provides a measurable mechanistic endpoint for prioritizing products for follow-up studies.

The particularly strong but donor-variable butyrate response to kimchi juice suggests that fermented foods may reveal responder and non-responder phenotypes in *ex vivo* models. Such interindividual variation is expected, because butyrate production depends on the endogenous microbiota’s capacity for primary substrate degradation, lactate and acetate cross-feeding, and ultimately butyrogenesis. Therefore, the observed response should not be interpreted solely as a direct property of the fermented food matrix, but as the outcome of interactions between the digested product and donor-specific microbial networks. Insights into interindividual variation in responses are highly valuable for optimizing study design of future human intervention trials.

### 4.3 Microbiota modulation

Shotgun metagenomic profiling showed that fermented foods and control substrates modulated microbiota composition in the fecal fermentation experiment in a product-specific manner. Despite the sequencing depth (on average 6 Gb/sample), yeasts were not detected (neither endogenous nor fermented food-derived).

As expected, scFOS strongly increased the relative abundance of *Bifidobacterium* and reduced Shannon diversity, reflecting selective stimulation of a limited group of saccharolytic taxa. In contrast, fermented foods induced more subtle but distinct changes, including modulation of taxa associated with butyrate production.

These taxonomic responses likewise overlap with the effects described previously but also illustrate the lack of a universal fermented-food microbiota signature. Increased abundance of *Bifidobacterium* and other lactic acid bacteria has been reported in several interventions and summarized in systematic reviews, whereas effects on alpha diversity are inconsistent and may depend on baseline microbiota, intervention duration and the diversity of fermented foods consumed (reviewed in: Chan et al., 2024; Leeuwendaal et al., 2022; Stiemsma et al., 2020). Findings for *Bacteroides* vary across studies. While some reviews report decreases following fermented food consumption, others describe positive or product-dependent associations with this genus (Chan et al., 2024; Leeuwendaal et al., 2022; Taylor & Holscher, 2018). Our findings for bifidobacteria, *Bacteroides*, and microbial diversity appear to be consistent with the product-dependent effects of fermented foods reported in the literature.

The increase in relative abundance of *A. hadrus* after exposure to pre-digested kimchi juice, kombucha and Yakult Plus, together with the donor-dependent increase in *Anaerobutyricum* relative abundance after exposure to pre-digested kimchi juice, provides a plausible microbial basis for the observed butyrate responses. Members of *Anaerostipes* and *Anaerobutyricum* are recognized lactate- and acetate-utilizing butyrate producers and may contribute to cross-feeding networks in which primary fermenters generate intermediates that are subsequently converted to butyrate. This interpretation is especially relevant because the relative abundance of *F. prausnitzii* decreased after exposure to pre-digested kimchi juice, despite increased butyrate production. Rather than being contradictory, this highlights that butyrate production is a distributed community function and should not be attributed to a single canonical butyrate producer. Previous fermented-food studies have also reported modulation of taxa commonly linked to butyrate production, including *F. prausnitzii* and members of other *Lachnospiraceae* and *Ruminococcaceae*, although findings differ among foods and populations (reviewed in: (Leeuwendaal et al., 2022; Stiemsma et al., 2020). Notably, some studies report an increase in *F. prausnitzii*, whereas in our model, its relative abundance decreased after exposure to kimchi juice. The simultaneous increase in butyrate and in alternative lactate-utilizing butyrate producers such as *Anaerostipes* and *Anaerobutyricum* suggests that this apparent discrepancy reflects functional substitution within the butyrate-producing guild rather than an inconsistency at the level of community function.

Product-associated bacterial species were also detected after fecal fermentation of pre-digested fermented foods. *Lacticaseibacillus paracasei* was detected in Yakult Plus samples, while several kimchi-associated lactic acid bacteria, including *Lactiplantibacillus*, *Latilactobacillus*, *Leuconostoc* and *Levilactobacillus* species, were detected in kimchi juice samples. These findings are consistent with the presence of fermented-food-derived microbial DNA, but shotgun metagenomics alone cannot distinguish DNA from live, damaged, or dead cells. This is an important limitation, especially in the context of fermented foods, where both viable microbes and non-viable microbial cells or cell components may have biological activity and thus biological relevance. However, donor-dependent variation in the relative abundance of some product-associated taxa may suggest that at least some organisms persisted or grew under fecal fermentation conditions.

Additional viability assays, metatranscriptomics or culture-based approaches would be needed to confirm metabolic activity. The detection of fermented-food-associated bacterial species following both digestion and colonic fermentation aligns with evidence from metagenomic studies as well as intervention trials showing that microorganisms from fermented foods can be recovered from the human gut, often transiently. Large-scale genome-resolved analyses have identified closely related lactic acid bacterial strains in fermented foods and human fecal metagenomes, supporting fermented foods as a source of food-borne microorganisms reaching the intestine (Pasolli et al., 2020), while reviews of human interventions document recovery of ingested strains during or shortly after consumption populations (reviewed in: (Leeuwendaal et al., 2022; Stiemsma et al., 2020). In our study, recovery after simulated digestion, ultrafiltration and 20 h fermentation further indicates that the platform can capture exposure conditions, although—as noted above—the metagenomic signal itself cannot establish whether the detected cells remain viable.

### 4.4 Fermented foods alter metabolites relevant to gut health and gut–brain communication

The targeted metabolomics data indicate that fermented foods altered the production or consumption (delta-values compared to timepoint 0) of several metabolites with potential relevance to gut health, mucosal immunity and gut–microbiota–brain communication (Marco et al., 2017). These included GABA, serotonin, dopamine (non-significant), kynurenine-pathway metabolites, indole derivatives and the polyamine spermidine. Such metabolites are increasingly recognized as microbial or microbiota-modulated mediators of host physiology (Agus et al., 2018; O’Mahony et al., 2015; Strandwitz, 2018; Valles-Colomer et al., 2019; Vuong et al., 2017).

GABA is of particular interest because microbial GABA metabolism has been linked to gut–brain communication and mental health-associated microbiome signatures, and the abundance of GABA-producing gut bacteria has been reported to be inversely associated with depression-related symptoms, suggesting that microbial GABA production may influence central nervous system function (Strandwitz, 2018; Valles-Colomer et al., 2019). In this study, exposure to scFOS and all fermented foods increased GABA production in the fecal fermentation, with the strongest response observed for kimchi juice in a subset of donors. This may reflect stimulation of resident GABA-producing bacteria, product-associated lactic acid bacteria, or both. Lactic acid bacteria isolated from fermented foods, including kimchi, have previously been reported to produce GABA (Cui et al., 2020; Lee et al., 2022), supporting the plausibility of this observation. However, the physiological relevance of increased GABA in an *ex vivo* fermentation supernatant remains uncertain because the current model does not capture host uptake, epithelial metabolism, receptor exposure, or neural signaling. The recent observation that bacterially derived GABA exerts neuroprotective effects in nematodes is particularly noteworthy given growing evidence that microbial GABA contributes to gut–brain communication in humans (Nagpal & Cryan, 2021). To our knowledge, increased colonic microbial GABA formation after exposure to whole fermented foods has not yet been demonstrated consistently in human intervention studies. Current reviews mainly infer gut–brain relevance from the capacity of fermented-food microorganisms to produce neuroactive compounds, from preclinical studies, or from broader changes in microbiota and immune signaling (Balasubramanian et al., 2024; Schneider et al., 2025). The reproducible direction of the GABA response across the tested fermented foods is therefore a potentially novel finding of this study and supports its further evaluation using time-resolved fermentation, viability or expression measurements and host-responsive models.

Exposure to fermented foods also altered tryptophan-related metabolism in fecal fermentations. Tryptophan metabolism forms a key interface between diet, microbiota, immunity and the gut–brain axis (Agus et al., 2018; Gao et al., 2018). Microbial indole derivatives such as IAA, IPA and ILA can influence epithelial and immune function, including signaling through the AhR and, for IPA, the PXR (Flannigan et al., 2023; Venu et al., 2019; Yang et al., 2025; Yu et al., 2023). The observation that exposure to fermented foods was associated with changes in levels of IAA (non-significant), IPA, ILA (non-significant), kynurenine and kynurenic acid suggests that these products can redirect microbial aromatic amino acid metabolism rather than simply increasing or decreasing total tryptophan conversion.

The decrease in indole production observed for several products may also be biologically relevant, as indole serves as the precursor of the uremic toxin indoxyl sulfate and is associated with proteolytic fermentation. Excessive protein fermentation is generally considered less desirable because these metabolites can impair epithelial barrier function, promote inflammation, and increase uremic toxin production after hepatic metabolism (Agus et al., 2018; Roager & Licht, 2018). Indole is a central microbial tryptophan metabolite, but its health relevance depends on concentration, site of production, and downstream conversion. A shift away from indole toward other indole derivatives, such as ILA, IAA or IPA, could indicate altered metabolic routing through pathways with different implications for epithelial and immune signaling (Roager & Licht, 2018). However, because tryptophan-derived metabolites can be produced and consumed by multiple taxa, these data should be interpreted as evidence of altered community metabolism rather than direct proof that a specific pathway is activated. Interestingly, a recent study reports on how *Bifidobacterium* species salvage exogenous indole to synthesize ILA via tryptophan (Yong et al., 2024). As for GABA, clinical evidence that fermented-food consumption increases microbiota-derived ILA or IPA remains limited. Scientific literature supports the biological plausibility of such effects because fermented foods can supply lactic acid bacteria and substrates capable of altering aromatic amino acid metabolism, but human studies have rarely included targeted measurement of these indole derivatives (Balasubramanian et al., 2024). The trends toward increased production of ILA and IPA observed here should therefore be regarded as exploratory but potentially important: both metabolites have been linked to epithelial barrier and immune-regulatory signaling, and their modulation may represent a previously underappreciated route through which fermented foods affect microbiota–host communication.

Spermidine is another metabolite of interest because polyamines have been implicated in epithelial homeostasis, gut barrier integrity and immune regulation (Carriche et al., 2021; Liu et al., 2020; Ma et al., 2020). The scFOS-induced shift from net spermidine consumption toward net production may therefore reflect a broader change in microbial amino acid and polyamine metabolism under carbohydrate-rich fermentation conditions. Intriguingly, the fermented foods had an inverse effect compared with scFOS. As with the neuroactive metabolites, the host relevance of this finding requires further substantiation in epithelial or immune-cell models.

### 4.5 Correlations suggest community-level metabolic organization

Correlation analysis between taxa, GBMs and metabolites provided biologically plausible associations, but these should be interpreted cautiously. A positive correlation between a taxon and a metabolite does not necessarily imply that the taxon directly produces the metabolite. The taxon may instead co-occur with the true producer, consume a precursor, benefit from the metabolite, or represent a broader ecological guild. This is particularly important in carbohydrate-driven fecal fermentations, where cross-feeding is central to community metabolism.

Several correlations nevertheless support the biological coherence of the current dataset. Butyrate concentrations correlated with known or plausible butyrate-associated taxa such as *A. hadrus*, *A. butyriciproducens* and *F. prausnitzii*. Lactate correlated with bifidobacteria, consistent with lactate production by *Bifidobacterium* species, whereas negative associations between lactate concentrations and other taxa may reflect lactate consumption and conversion into butyrate or propionate. Similarly, the relationship between *Bacteroides*/*Parabacteroides*, succinate and propionate is consistent with known succinate-mediated cross-feeding routes to propionate (Reichardt et al., 2014).

Acetate is more difficult to interpret as an endpoint metabolite, because it is both widely produced and widely consumed by gut microbes (Morrison & Preston, 2016). Acetate may therefore be better viewed as a cross-feeding currency within the fermentation ecosystem rather than a final metabolic output. A weak or complex association between acetate concentrations and acetate synthesis modules is therefore not unexpected; measured acetate reflects the net balance between production and utilization (Culp & Goodman, 2023).

The histamine–histidine relationship provides a useful example of a more interpretable precursor-product pattern. The positive correlation between histamine and *A. histaminiformans*, together with the negative correlation with histidine, is biologically plausible because *A. histaminiformans* was originally described as a histidine-utilizing, histamine-producing bacterium (Garner et al., 2002). Histamine production by food-associated and gut-associated bacteria, including lactic acid bacteria and *Enterobacteriaceae*, has also been described more broadly (DeBeer & Bell, 2024). However, this relatively clear example should not be generalized to all metabolites, because many of the measured compounds participate in multi-step, multi-organism metabolic networks.

Overall, the recurring taxa–metabolite associations suggest that the fermented (predigested) substrates shaped microbial guilds that differed in carbohydrate fermentation, organic acid turnover and aromatic amino acid metabolism. This community-level interpretation is more robust than assigning individual metabolites to individual taxa.

### 4.6 Gut Brain Modules support functional interpretation but do not directly predict metabolite flux

The analysis of GBMs added a functional metagenomic layer to the study. These modules were developed to capture microbial neuroactive potential and include pathways related to SCFA metabolism, tryptophan metabolism, and neurotransmitter-related functions (Valles-Colomer et al., 2019). In the present study, functional profiles showed substantial overlap between donors compared with taxonomic profiles, consistent with functional redundancy in the gut microbiome (Moya & Ferrer, 2016). However, individual GBMs did not always correspond directly to measured metabolite concentrations, which is not unexpected. Metagenomic pathway abundance reflects functional potential rather than activity, and metabolite accumulation depends on substrate availability, gene expression, enzyme activity, pathway completeness, cross-feeding and consumption. For example, GABA-related modules may not fully capture all relevant components of GABA production or export, and acetate synthesis modules may not correlate strongly with acetate concentrations because acetate is rapidly exchanged among community members. These discrepancies emphasize the value of combining metagenomics with direct metabolite measurements.

Even so, correlation analyses of metabolites with species relative abundances and GBMs identified both literature-supported and potentially novel associations. While several correlations were already described in the scientific literature, several significant associations involved taxa not previously linked to the corresponding metabolites. These observations may provide useful leads for future studies aimed at identifying microbial contributors to metabolite production or degradation. Nevertheless, correlation does not imply causation, and the observed relationships should be considered hypothesis-generating until confirmed by mechanistic evidence.

### 4.7 Limitations and future perspectives

Several limitations of the current study should be considered. First, MicroColon is a batch fermentation model and does not include host absorption, epithelial responses, immune signaling, peristalsis, mucosal architecture, or long-term ecological adaptation. Therefore, the model is best suited for studying acute microbial fermentation responses and generating mechanistic hypotheses, rather than directly predicting clinical efficacy. It enables high throughput, including testing fecal microbiota from several individuals in parallel. Second, the study assessed short-term fermentation over 20 h and therefore cannot capture repeated exposure or long-term fermented food consumption. This is particularly relevant when discussing concepts such as a “healthy microbiome”, which may depend on stable ecological changes over time. Third, shotgun metagenomics provided relative abundance data. Without absolute quantification by qPCR, flow cytometry or spike-in approaches, changes in relative abundance cannot be directly interpreted as changes in absolute bacterial numbers. This is important when discussing increases or decreases in specific taxa. Fourth, detection of product-associated species does not prove viability or activity, because DNA may originate from live, damaged or dead cells. Fifth, the fermented foods were tested at different concentrations based on digest characteristics and sugar content, meaning that effect sizes across products should not be interpreted directly against each other, or be interpreted as direct comparisons of equal serving sizes. Finally, targeted metabolomics for amino acids, tryptophan-pathway metabolites and neurotransmitters was performed in samples of six donors, making these results exploratory and requiring validation in larger donor panels.

Despite these limitations, the platform provides a valuable approach for exploring the bioactivity of fermented foods and other microbiota-targeted interventions, identifying donor-dependent response patterns and selecting metabolites or microbial taxa for follow-up studies. Future work could combine MicroColon screening with absolute microbial quantification, viability assessment, metatranscriptomics or metaproteomics, and time-resolved metabolomics. In addition, spent fermentation supernatants could be applied to epithelial, enteroendocrine, immune or neuronal co-culture models to test whether the observed metabolite profiles translate into host-relevant biological responses.

### 4.8 Concluding remarks

In conclusion, the present study suggests that fermented foods can modulate gut microbial composition and metabolic activity in a product-specific and donor-dependent manner. The strongest conclusion is not that these fermented foods directly affect the gut–brain axis, but that they alter microbial metabolic outputs relevant to gut barrier function, immune regulation, and gut–microbiota–brain communication. The integrated digestion–MicroColon platform therefore provides a biologically relevant screening tool to generate mechanistic hypotheses and to guide future human intervention studies.

## CRediT authorship contribution statement

**Guus Kortman**: Writing – original draft, Visualization, Project administration, Methodology, Investigation, Formal analysis, Data curation, Conceptualization. **Eric Hester**: Writing – review & editing, Visualization, Methodology, Formal analysis, Data curation, Conceptualization. **Nicolas Vecchini-Santaella**: Writing – review & editing, Visualization, Formal analysis, Data curation. **Avis Nugroho**: Writing – review & editing, Conceptualization, Resources. **Heekyoung Jung**: Writing – review & editing, Resources. **Claire Price**: Writing – review & editing, Conceptualization, Resources. **Sofia Dashko**: Writing – review & editing, Conceptualization, Resources. **Bruno Pot**: Writing – review & editing, Conceptualization, Resources. **Olaf Larsen**: Writing – review & editing, Conceptualization, Resources. **Rober Kemperman**: Writing – review & editing, Conceptualization, Resources. **Nabil Bosco**: Writing – review & editing, Conceptualization, Resources. **Jolanda Lambert**: Writing – review & editing, Formal analysis. **Koen Venema**: Writing – original draft, Conceptualization. **Gabriele Gross**: Writing – review & editing, Conceptualization.

## Acknowledgements

The authors would like to thank Ingrid van Alen, Marke Beerthuyzen, Soenita Goerdayal, Simon Jacobs, Elly Lucas, Sabri Cebeci and Guido Staring for their technical support in the experiments.

