## Supplementary figures and tables for "Fermented foods modulate gut microbiota composition and metabolism in the fecal fermentation MicroColon model: potential implications for gastrointestinal health and the gut-brain axis"

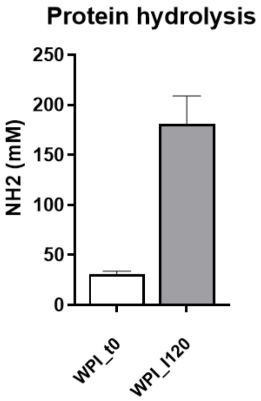


**Figure S1** – OPA analysis illustrating amino groups determined in samples collected after pre-digestion of fermented food products. Results indicate that protein was hydrolyzed in the whey protein isolate (WPI) control during pre-digestion.

**Table S1** – mono/disaccharide content after pre-digestion and ultrafiltration

| Product | Sample | Lactose | Galactose | Glucose | Fructose | Unknown1 |
| --- | --- | --- | --- | --- | --- | --- |
| **Kimchi juice** | t0 | 0 | 0 | 3.9 | 0.3 | 9 |
| **Kimchi juice** | I120 + UF | 0 | 0 | 2.3 | 0 | 4.9 |
| **Kombucha** | t0 | 0 | 0 | 33.4 | 31.7 | 0 |
| **Kombucha** | I120 + UF | 0 | 0 | 17.2 | 20.3 | 0 |
| **Yakult Plus** | t0 | 9.9 | 0 | 5.4 | 4.7 | 0 |
| **Yakult Plus** | I120 + UF | 7.5 | 0 | 3.3 | 3.6 | 0 |

Unknown1 is likely sugar, but did not match one of the standards included (Stachyose, Raffinose, Sucrose, Maltose, Lactose, Glucose, Lactulose, Xylose, Galactose, Rhamnose, Arabinose, Mannose, Fructose, Meso-Erythritol, Mannitol)

**Table S2** – Reproducibility of pH at t20 in the non-treated (water) control duplicates

| Donor | pH_replicate 1 | pH_replicate 2 |
| --- | --- | --- |
| adult 50 | 5.18 | 5.22 |
| adult 51 | 5.4 | 5.36 |
| adult 52 | 5.37 | 5.45 |
| adult 53 | 5.61 | 5.69 |
| adult 54 | 5.29 | 5.34 |
| adult 55 | 5.24 | 5.24 |
| adult 56 | 5.32 | 5.18 |
| adult 57 | 5.20 | 5.36 |
| adult 58 | 5.24 | 5.24 |
| adult 59 | 5.30 | 5.29 |

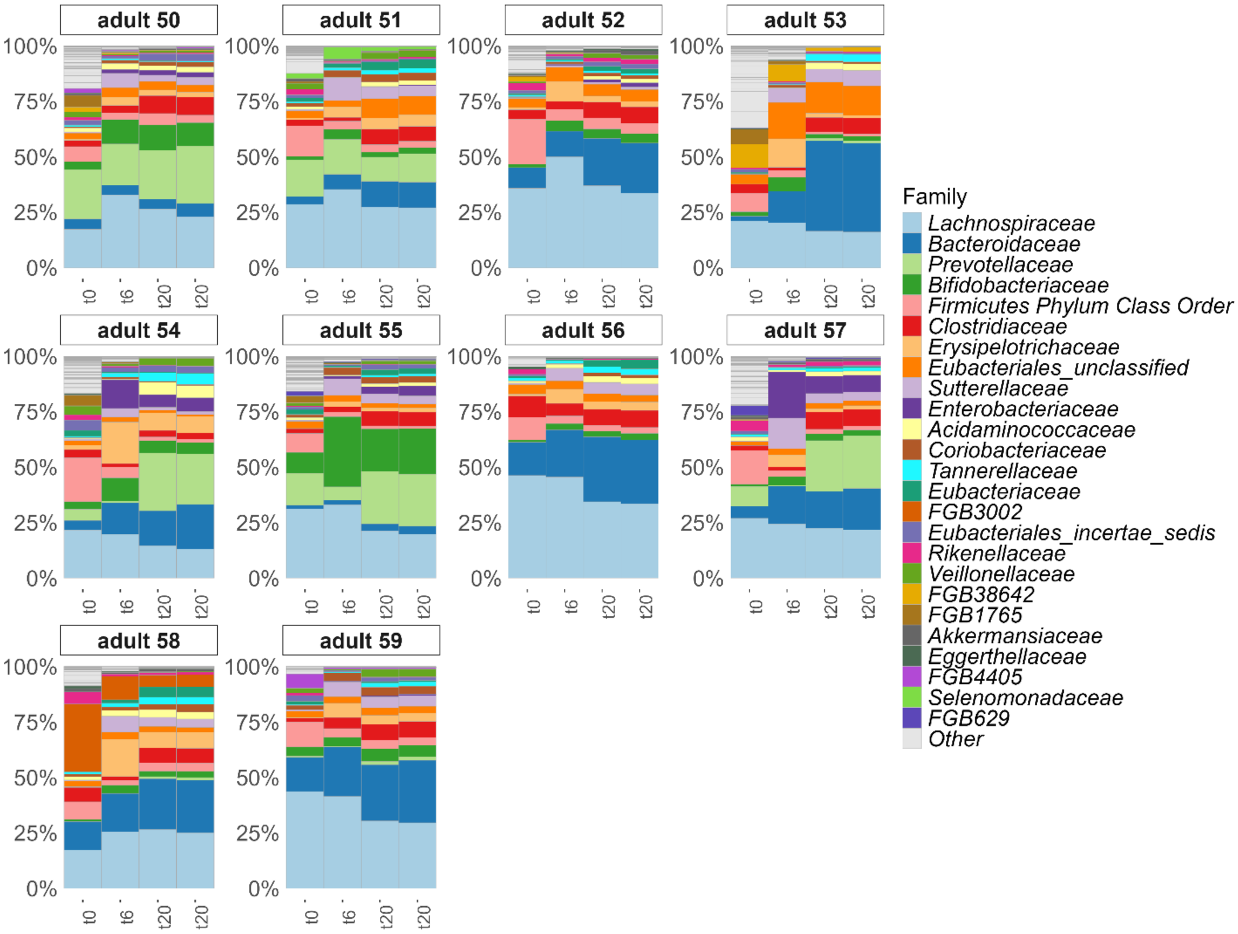



**Figure S2** – Microbiota composition determined in samples from the fecal fermentation experiment collected at different time points (t= 0, t= 6 and t= 20h, with duplicate non-treated (water) control samples displayed for timepoint t= 20), plotted per individual donor. Microbiome family level composition (top-25) illustrate shifts in relative abundance over time, while illustrating reproducibility in duplicate samples collected at t= 20.

**Table S3** – Diversity indices calculated based on microbiota composition determined in non-treated (water) control samples from the fecal fermentation experiment collected at different time points (t= 0, t= 6 and t= 20h, with duplicate samples displayed for timepoint t= 20), per individual donor. Results indicate a decrease in diversity and richness for all samples across donors over time during the experiment, with reproducible results obtained from analyses of duplicate samples at t= 20.

| Shannon | t0 | t6 | t20_1 | t20_2 |
|---|---|---|---|---|
| **adult 50** | 4.28 | 3.88 | 3.92 | 3.82 |
| **adult 51** | 4.09 | 3.54 | 3.90 | 3.82 |
| **adult 52** | 4.20 | 3.91 | 4.05 | 4.06 |
| **adult 53** | 3.93 | 3.47 | 3.41 | 3.41 |
| **adult 54** | 4.59 | 3.70 | 3.34 | 3.40 |
| **adult 55** | 4.35 | 3.39 | 3.43 | 3.37 |
| **adult 56** | 3.96 | 3.58 | 3.71 | 3.71 |
| **adult 57** | 4.69 | 3.41 | 3.50 | 3.43 |
| **adult 58** | 3.56 | 3.83 | 4.03 | 4.02 |
| **adult 59** | 3.58 | 3.54 | 3.82 | 3.82 |

| Richness | t0 | t6 | t20_1 | t20_2 |
|---|---|---|---|---|
| **adult 50** | 331 | 241 | 214 | 191 |
| **adult 51** | 295 | 182 | 174 | 175 |
| **adult 52** | 299 | 206 | 185 | 180 |
| **adult 53** | 248 | 224 | 147 | 157 |
| **adult 54** | 358 | 244 | 169 | 167 |
| **adult 55** | 389 | 250 | 165 | 170 |
| **adult 56** | 182 | 149 | 143 | 145 |
| **adult 57** | 317 | 215 | 166 | 168 |
| **adult 58** | 244 | 193 | 169 | 175 |
| **adult 59** | 155 | 121 | 118 | 122 |

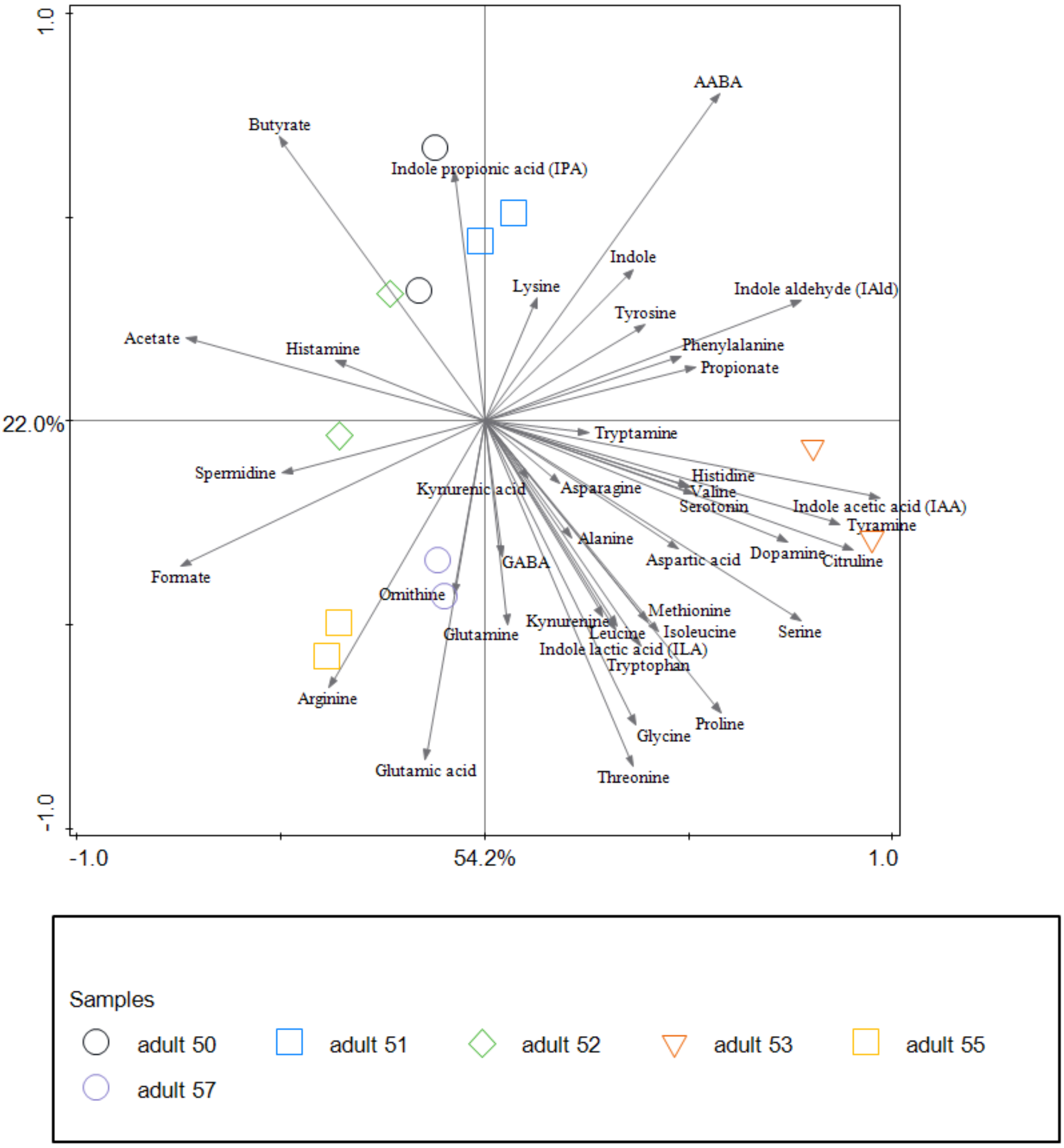


**Figure S3** – PCA based on targeted metabolomics analysis in non-treated (water) control samples from the fecal fermentation experiment collected at t= 20h. Results illustrate reproducibility of duplicate samples per donor (sample symbols; 6 randomly selected donors only). Metabolite concentrations are MinMax-scaled.

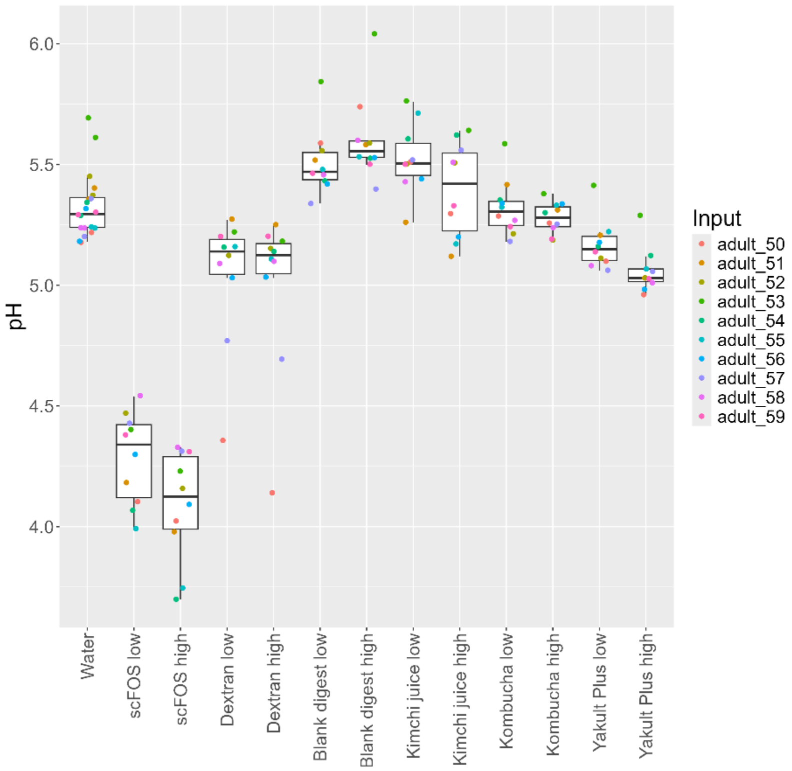


**Figure S4** – pH values measured in culture medium after t= 20 hours of fecal fermentation, plotted per individual donor. Lower pH values indicates higher general metabolic activity in of the gut microbiota in response to test materials. High/low indicates arbitrary concentrations of the test materials.

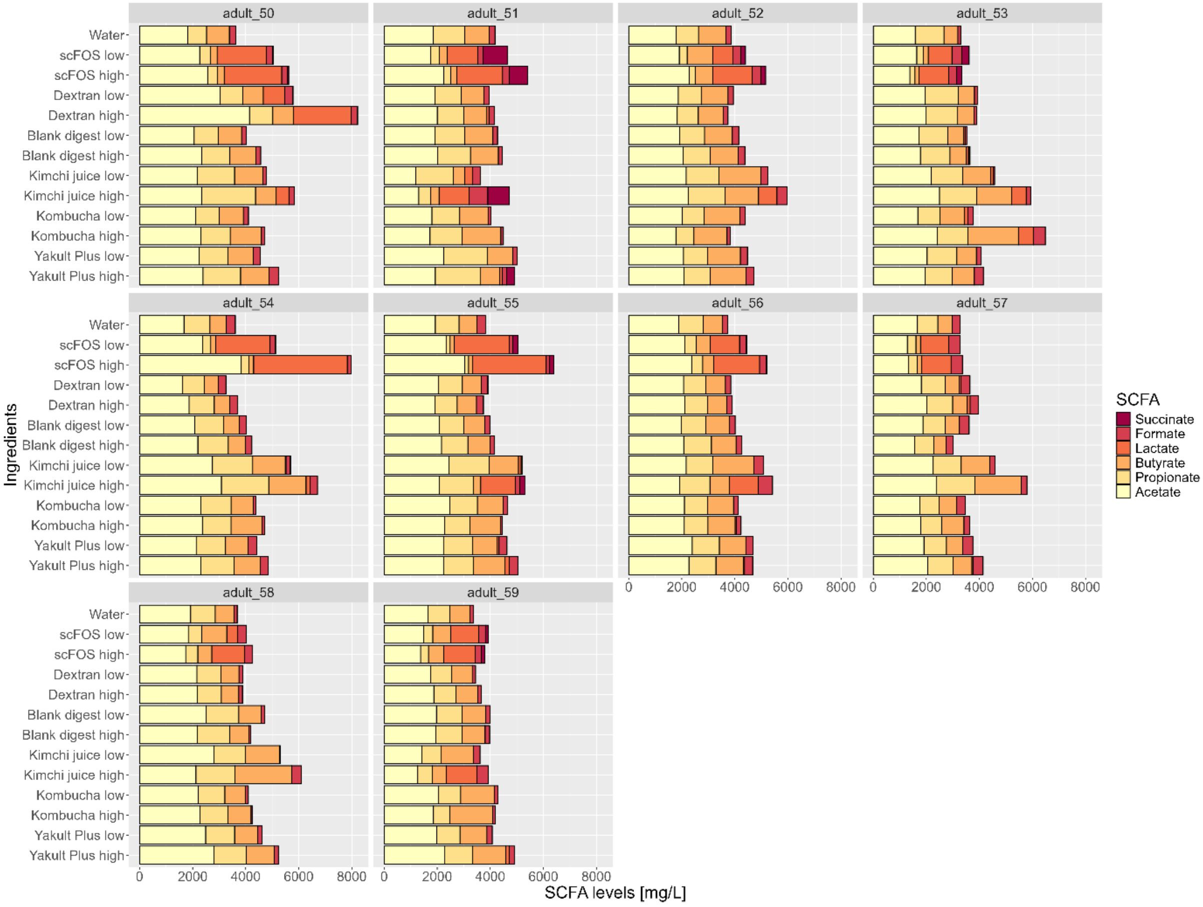


**Figure S5** – Organic acids concentrations measured in samples inoculated with fecal material from all 10 donors samples, collected after t= 20 hours of fecal fermentation. High/low indicates arbitrary concentrations of the test materials. Results illustrate dose-responsiveness as well as interindividual variation.

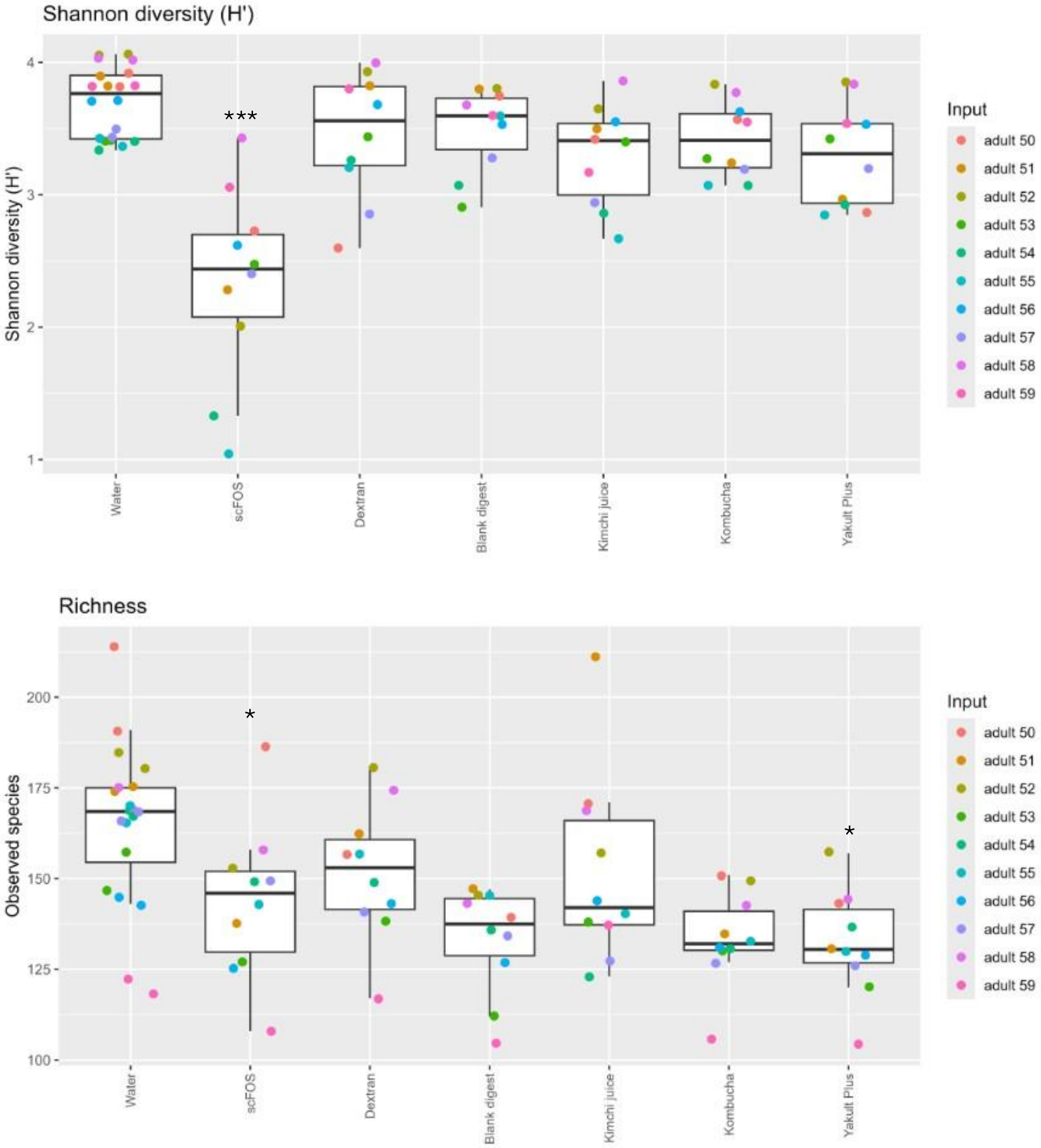


**Figure S6** – Microbiome α-diversity based on gut microbiota composition determined in samples collected after t= 20 hours of fecal fermentation after exposure to high concentrations of the test materials. Shannon diversity, reflecting diversity and evenness, was only significantly decreased after exposure to scFOS ($p < 0.001$) as compared to untreated water control conditions. Richness (i.e. number of observed species) was slightly reduced after exposure to scFOS compared to untreated water control conditions ($p < 0.05$), and after exposure to pre-digested Yakult Plus compared to blank digest conditions ($p < 0.05$).

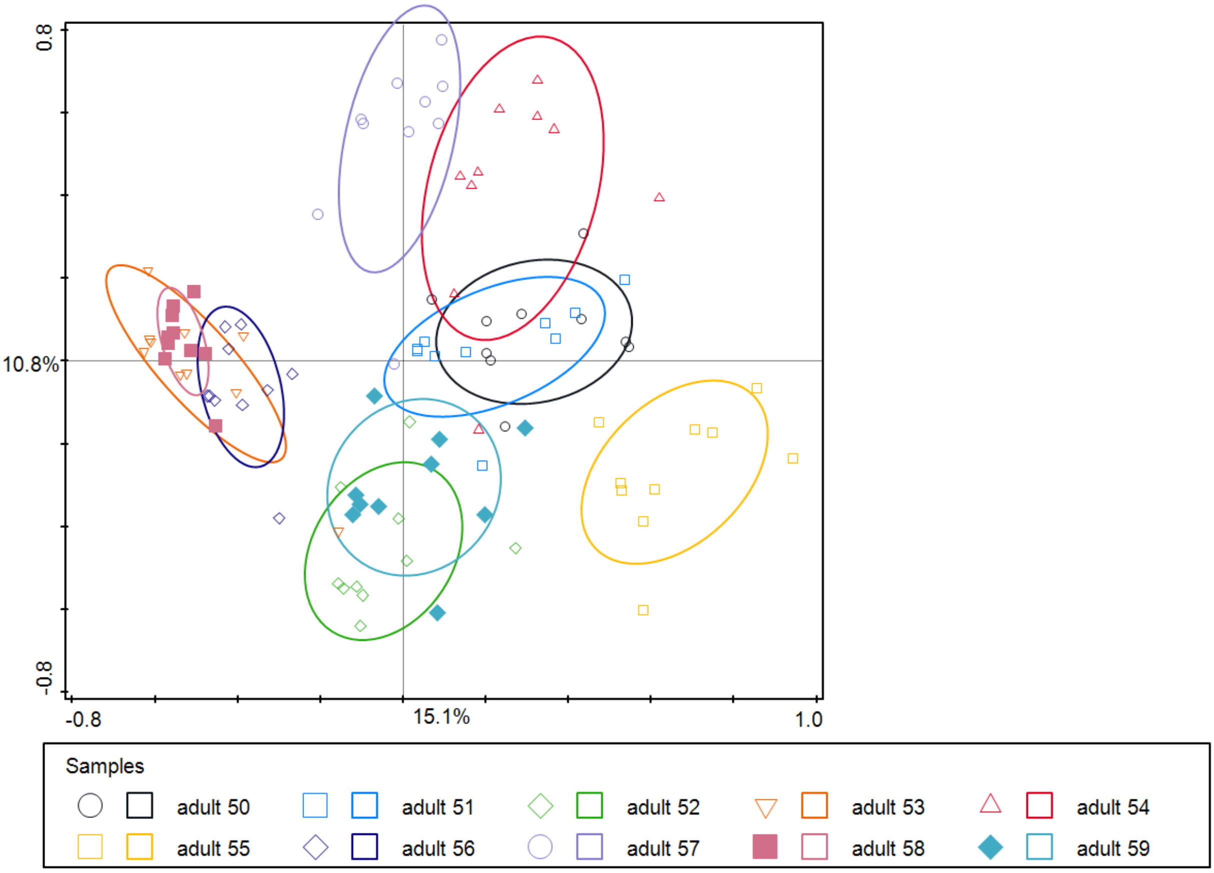


**Figure S7** – PCoA (Bray-Curtis) based on microbiota composition determined in all samples collected during the fecal fermentation experiment (t= 0, t= 6 and t= 20h), illustrating clustering by donor.

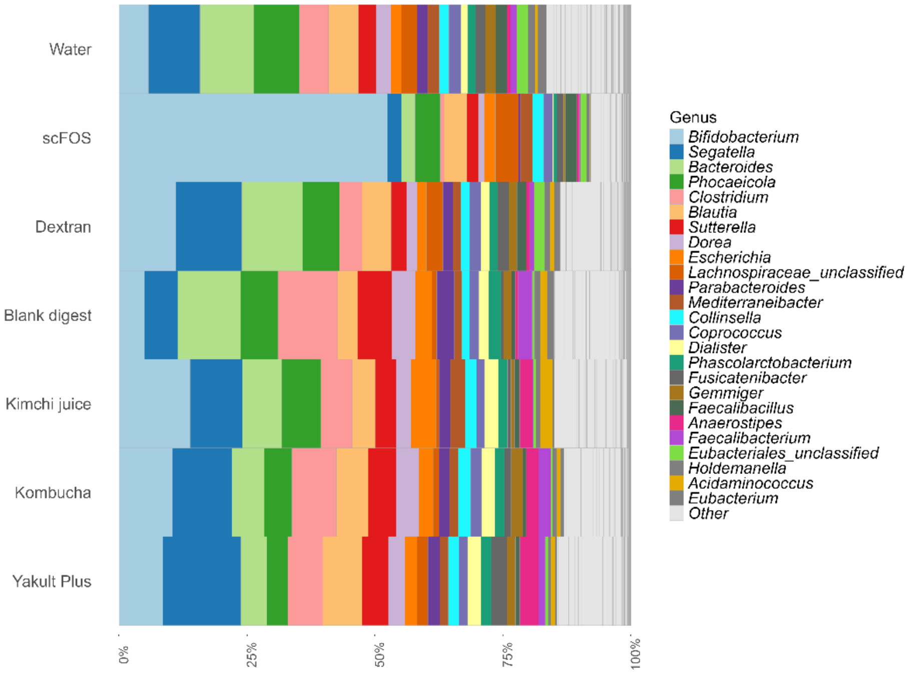


**Figure S8** –Relative abundance of top 25 most abundant genera reflecting microbiome composition determined in samples collected after t= 20 hours of fecal fermentation (average values shown based on n= 10 donors).

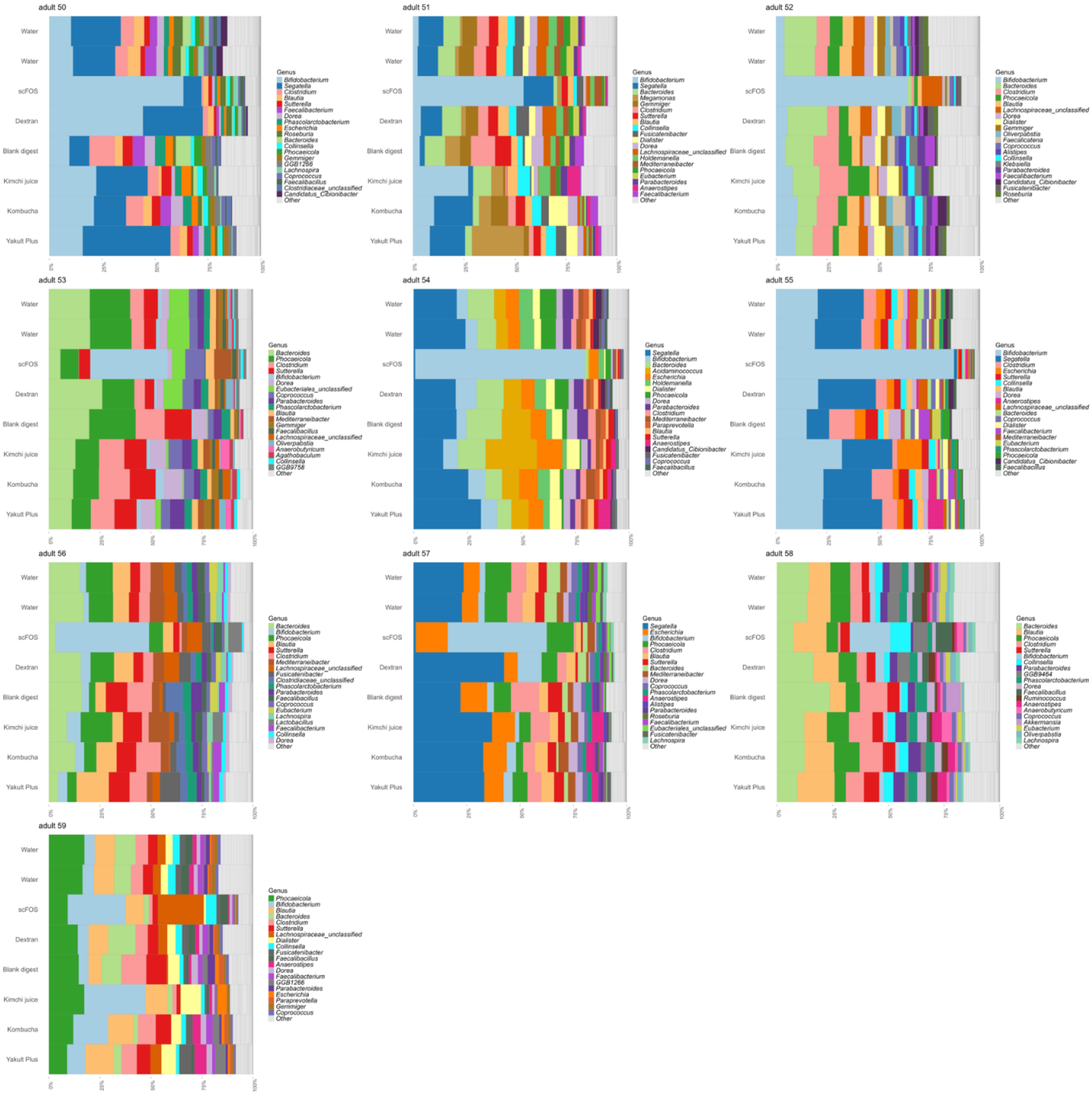


**Figure S9** – Relative abundance of top 25 most abundant genera reflecting microbiome composition determined in samples collected after t= 20 hours of fecal fermentation (data shown per individual donor).

**Table S4** – Fermented foods associated bacterial species that were detected in samples collected after t= 20 hours of fecal fermentation specifically in conditions after exposure to pre-digested Yakult Plus or Kimchi juice.

| **Species** | **Product** | **P. adj** | **Median relative abundance (%)** | **Range** |
| --- | --- | --- | --- | --- |
| *Lacticaseibacillus paracasei* | Yakult Plus | P <5.4E-14 | 1.25 | 0.77 – 1.61 |
| *Companilactobacillus heilongjiangensis* | Kimchi juice | 7.19E-07 | 0.0038 | 0 - 0.017 |
| *Companilactobacillus kimchiensis* | Kimchi juice | 3.16E-12 | 0.2709 | 0.0118 - 0.889 |
| *Lactiplantibacillus dongliensis* | Kimchi juice | 1.65E-10 | 0.0091 | 0 - 0.026 |
| *Lactiplantibacillus pingfangensis* | Kimchi juice | 3.39E-09 | 0.0226 | 0.002 - 0.078 |
| *Lactiplantibacillus SGB69405* | Kimchi juice | 2.86E-03 | 0.0000 | 0 - 0.014 |
| *Lactiplantibacillus xiangfangensis* | Kimchi juice | 8.22E-07 | 0.0029 | 0 - 0.014 |
| *Latilactobacillus curvatus* | Kimchi juice | 1.54E-06 | 0.0142 | 0.002 - 0.070 |
| *Latilactobacillus sakei* | Kimchi juice | 5.45E-14 | 1.0637 | 0.526 - 3.26 |
| *Leuconostoc carnosum* | Kimchi juice | 4.67E-12 | 0.0575 | 0.026 - 0.199 |
| *Leuconostoc citreum* | Kimchi juice | 6.92E-04 | 0.0010 | 0 - 0.017 |
| *Leuconostoc mesenteroides* | Kimchi juice | 1.87E-12 | 0.1462 | 0.073 - 0.52 |
| *Leuconostoc rapi* | Kimchi juice | 8.52E-06 | 0.0049 | 0 - 0.027 |
| *Levilactobacillus fuyuanensis* | Kimchi juice | 3.25E-07 | 0.0020 | 0 - 0.008 |
| *Levilactobacillus lanxiensis* | Kimchi juice | 6.42E-07 | 0.0036 | 0 - 0.016 |
| *Levilactobacillus lindianensis* | Kimchi juice | 2.21E-06 | 0.0051 | 0 - 0.020 |
| *Levilactobacillus parabrevis* | Kimchi juice | 2.16E-04 | 0.0006 | 0 - 0.007 |
| *Levilactobacillus senmaizukei* | Kimchi juice | 2.36E-02 | 0.0000 | 0 - 0.002 |
| *Levilactobacillus sp 213 9 3* | Kimchi juice | 6.32E-11 | 0.0510 | 0.002 - 0.164 |
| *Levilactobacillus tangyuanensis* | Kimchi juice | 7.11E-10 | 0.0133 | 0 - 0.042 |
| *Levilactobacillus wangkuiensis* | Kimchi juice | 2.92E-09 | 0.0247 | 0 - 0.072 |
| *Levilactobacillus yonginensis* | Kimchi juice | 1.54E-11 | 0.0401 | 0.004 - 0.121 |
| *Limosilactobacillus mucosae* | Kimchi juice | 7.56E-03 | 0.0007 | 0 - 0.018 |
| *Secundilactobacillus malefermentans* | Kimchi juice | 4.12E-09 | 0.0237 | 0 - 0.086 |

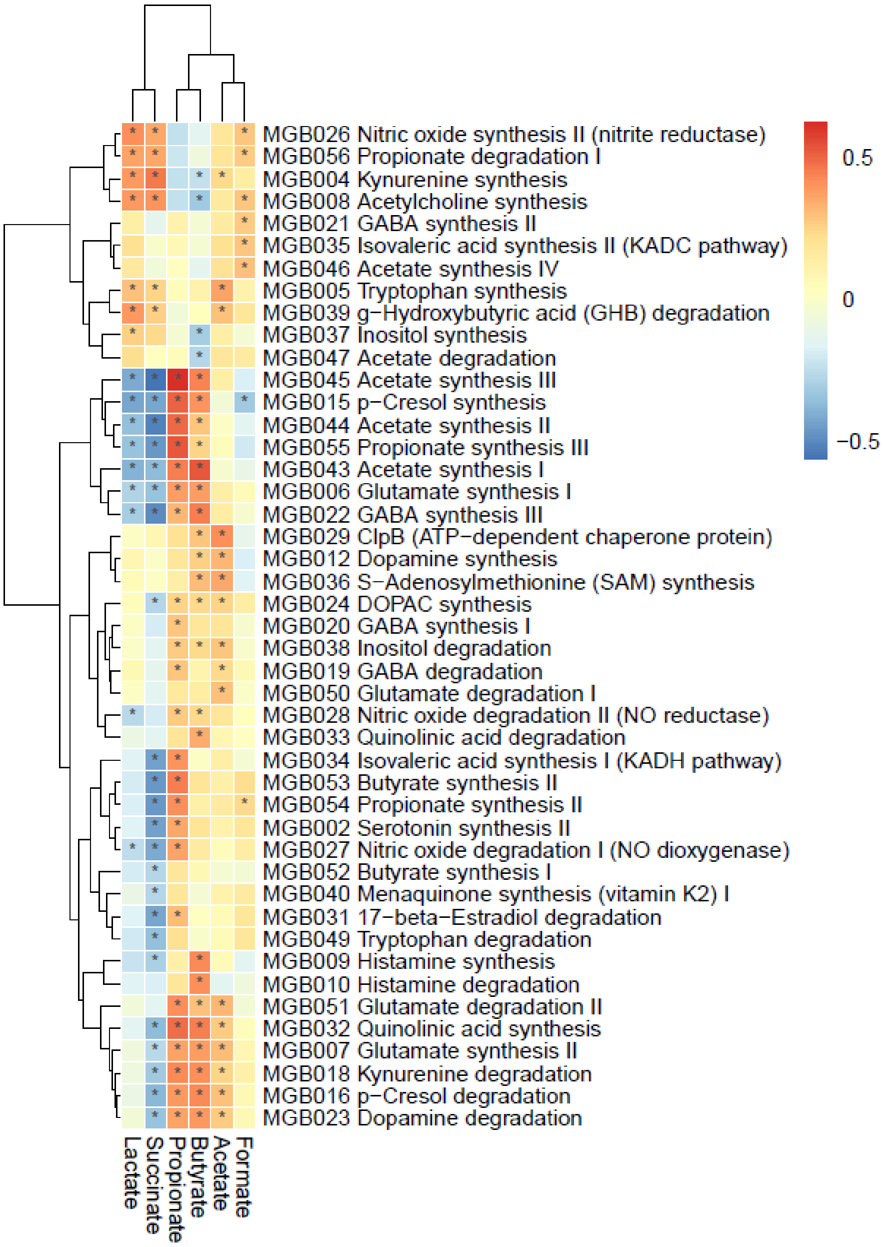


**Figure S10** – Heatmap displaying correlations of SCFA concentrations measured in samples collected after t= 20 hours of fecal fermentations with relative abundances of GBMs. Correlations with $r > 0.2$, or $r < -0.2$, and with $p < 0.05$ (indicated by an asterisk) for at least one correlation in a row are shown. Only GBMs with a sample prevalence of at least 10% were included in the analysis.

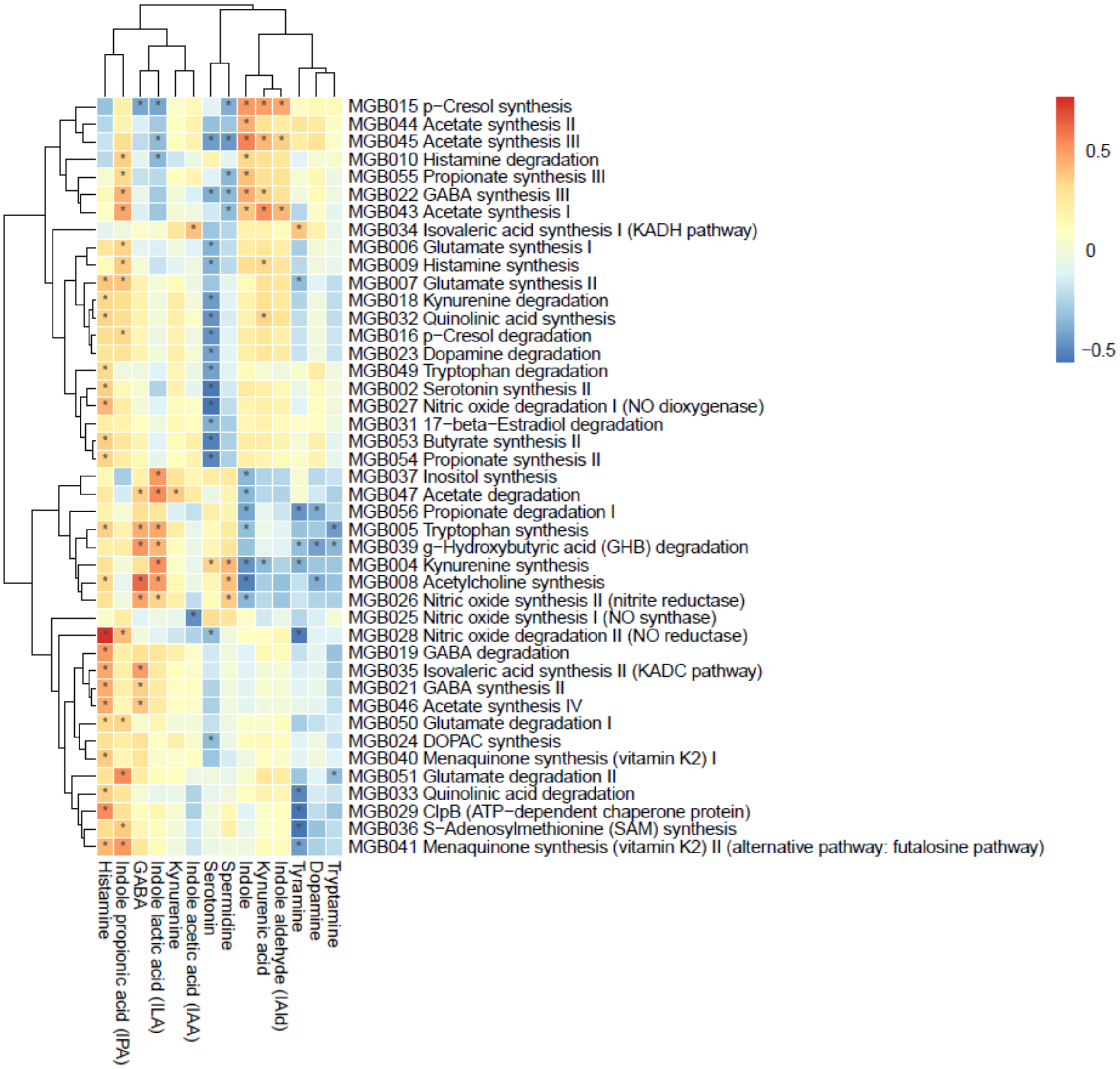


**Figure S11** – Heatmap displaying correlations of metabolite levels (delta t=20-t=0) with relative abundances of GBMs determined in samples collected after t= 20 hours of fecal fermentations. Correlations with $r > 0.2$, or $r < -0.2$, and with $p < 0.05$ (indicated by an asterisk) for at least one correlation in a row are shown. Only GBMs with a sample prevalence of at least 10% were included in the analysis.
